# Nuclear geometry predicts local nuclear pore dilation through envelope tension

**DOI:** 10.64898/2026.12.09.772547

**Authors:** Gotthold Fläschner, Marc Molina-Jordán, Anabel-Lise Le Roux, Timon André, Aina Albajar, Cristina de la Parte, Maddi Garcia-Ayerbe, Roi Eliasian, Miguel González-Martín, Ignasi Granero-Moya, Wanlu Zhang, Joaquim Torra, Xavier Trepat, Jan Ellenberg, María García-Parajó, Barak Raveh, Jonas Ries, Ion Andreu, Pere Roca-Cusachs

**Author notes:** These authors contributed equally to this work (Gotthold Fläschner, Marc Molina-Jordán). Correspondence to Gotthold Fläschner, Jonas Ries, Ion Andreu or Pere Roca-Cusachs.

## Abstract

Biological shapes encode information about mechanical forces and could thereby reveal the state of mechanosensitive molecular structures. Here, we establish such a shape–mechanics–molecule relationship for the eukaryotic cell nucleus, a mechanically loaded organelle whose envelope regulates molecular exchange through nuclear pore complexes (NPCs). We show that micrometre-scale nuclear geometry predicts, across the nuclear envelope, the spatial pattern of both mechanical tension and the nanometre-scale dilation state of individual NPCs. Combining imaging with theoretical and computational modelling, we demonstrate that nuclear shape and the resulting spatial distribution of envelope tension emerge from the interplay between isotropic nuclear pressure and anisotropic external forces. Super-resolution imaging further reveals that tension dilates both the NPC inner ring and its central transport channel, increasing nucleocytoplasmic transport. This relationship enables nuclear shape to report through a unified framework how perturbations including osmotic pressure, cytoskeletal contractility and substrate stiffness redistribute envelope tension and alter NPC conformation. Our results establish biological shape as a quantitative bridge between cellular-scale mechanics and molecular-scale mechanosensitive conformational states.

## INTRODUCTION

Biology is characterized by a strong association between shape and function, which is mediated by mechanical forces^1^. The underlying fundamental principle is that mechanical forces will both sculpt the shape of biological entities, and also spatially pattern force-sensitive molecular structures determining function. A major implication of this generally accepted paradigm is that it should be possible to use biological shapes to infer mechanical forces, and then use these forces to predict the spatial patterning of the structure of mechanosensitive molecular complexes. Whereas the first step of force inference has been addressed, particularly at the scale of epithelial tissues and developing embryos^2–5^, the second step addressing mechanosensitive molecular conformation remains largely unexplored.

Such a shape-force-molecular function link would be useful in many biological scenarios, but a particularly relevant one is the nucleus of eukaryotic cells. Nuclear shapes can be very variable depending on the biological context, and have been used to predict pathological conditions in cancer^6–8^ or senescence^9^. Further, nuclei are subjected to forces exerted through the cytoskeleton via the Linker of Nucleus and Cytoplasm (LINC) complex^10^, and contain a clearly identifiable mechanosensitive molecular structure, the nuclear pore complex (NPC). NPCs dilate in response to mechanical tension applied to the nucleus surface, the nuclear envelope (NE)^11,12^, affecting nucleocytoplasmic transport^13^ and the localization of transcription factors^11,13^. Here, we study the micrometer-scale shape of the nucleus, and show that it can be harnessed to infer the anisotropic spatial distribution of effective tension across the NE. The inferred mechanical pattern accounts for spatial differences in nanometer-scale NPC dilation across mechanical perturbations, accompanied by changes in nucleocytoplasmic transport.

## Results

To probe how nuclear shape and mechanics are related, we first used confocal microscopy to image the Hoechst-stained nuclei of HeLa cells seeded on glass substrates, before and after applying osmotic shocks (**Fig. 1a**). We then processed the data to quantify three-dimensional (3D) nuclear shapes (see methods). Osmotic shocks provide a nominally isotropic perturbation yet 3D confocal images of HeLa cells obtained before and after applying hypo– and hyper-osmotic shocks showed that the magnitude of the displacement of the nuclear surface is not spatially uniform (**Fig. 1a**). This deformation pattern may arise simply from the oblate geometry of the nucleus, as an isotropic pressure will anisotropically deform a non-spherical object. However, it could also involve constraints or forces imposed by surrounding cellular structures.

**Fig. 1.**
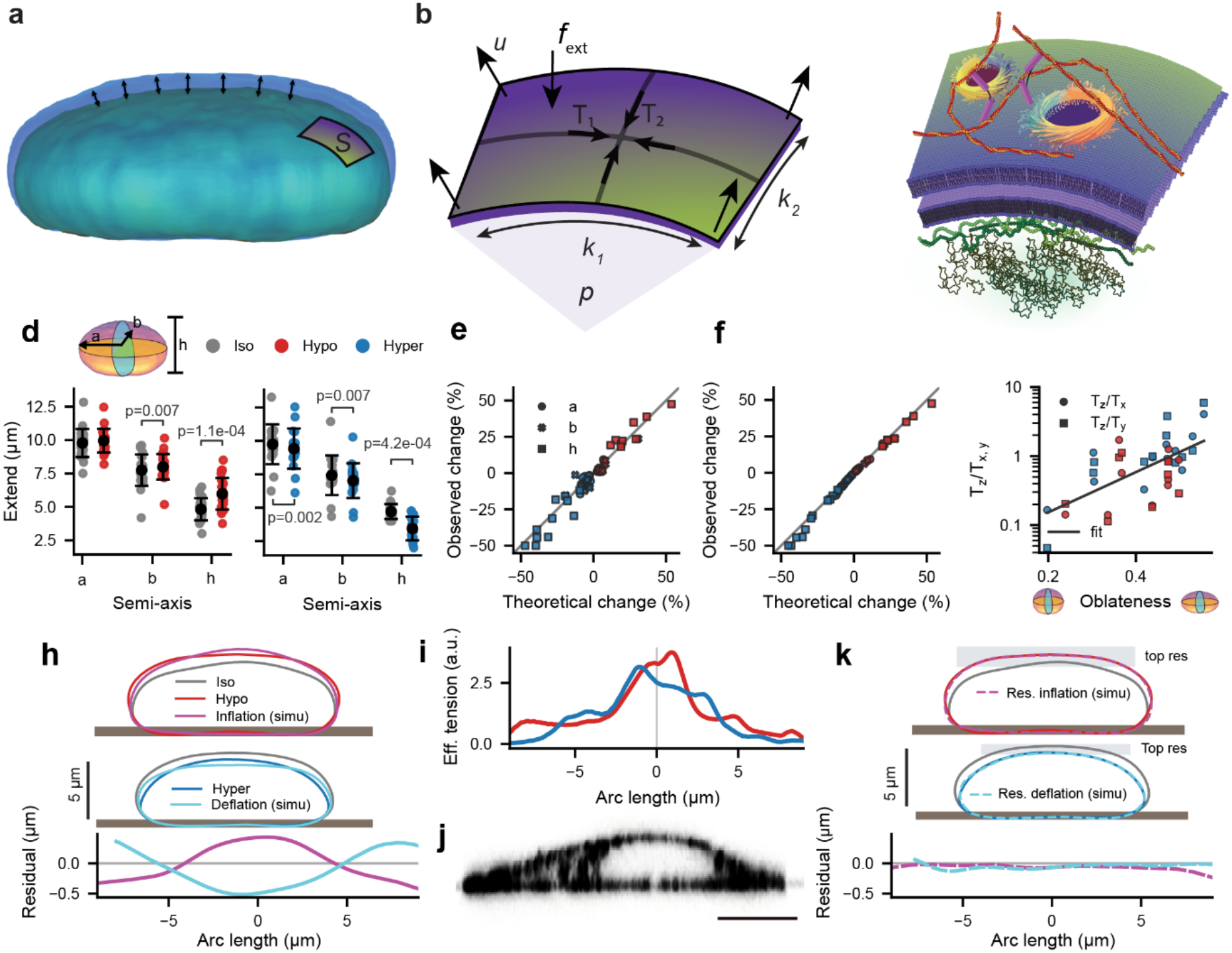
Nuclear shape changes under osmotic perturbation are captured by a pressure-driven elastic shell model with an apical boundary resistance. a, Three-dimensional average nuclear surface in iso– and hypo osmotic conditions. Arrows indicate local normal displacement. *S* is an arbitrary nucleus patch subject to the description of the model. Scale bar, 5 um (n=20/21 nuclei for iso/hypo). b, Model schematic showing a nuclear surface patch with two local principle curvatures *k*_1_, *k*_2_ and in-plane tensions *T*_1_, *T*_2_. The nucleus is subjected to an isotropic pressure *p* and potentially also to an anisotropic external force f_ext_, which result in a displacement field *u*. c, Schematic of the nuclear envelope, lamina, chromatin and perinuclear filaments used to motivate a coarse-grained mechanical description of nuclear deformation. d, Nuclei semi-axis lengths measured before and after hypoosmotic or hyperosmotic shock, compared with isotonic controls (n=24 paired nuclei for iso/hypo and n=18 paired nuclei for iso/hyper from three independent experiments; two-sided Wilcoxon signed-rank test). e,f, Observed versus theoretical nuclear axis changes without (e) or with (f) anisotropic tension. g, Relationship between the fitted stress anisotropy and nuclear oblateness. h, Average nuclear contours (through the nuclear apex and along the long semi axes) of nuclei under iso/hyper/hypoosmotic condition as well as predictions obtained by inflating/deflating the isosmotic contour using the baseline model. Residuals are plotted along the apical arc length, with 0 being at the apex. i, Effective tension profiles inferred from inflating/deflating the iso-osmotic contour to match the measured hypo/hyperosmotic contours. j, Confocal image of an actin-stained nucleus. k, Measured contours as in h and result of a model inflating and deflating the isosmotic contour with an assumed apical/top resistance. Residuals are plotted along the apical arc length, with 0 being at the apex. Data are presented as mean +/-s.d.

To unravel the contributions of geometry and external forces, we assumed a thin shell framework for the NE as done previously^14–16^, and developed a paired-state theoretical model (**Fig. 1b**) that compares nuclear shapes before and after the osmotic shock perturbation (**Supplementary Note**). The model describes the NE displacement field *u* through the differential equation:

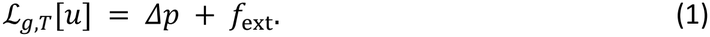

Here, the differential operator ℒ_*g*,*T*_ is determined by the measured initial geometry *g* and the effective in-plane stress resultant *T*; *f*_ext_ is an external constraint or force, and *Δp* is a pressure change. The tensor *T* captures the background mechanical response of the NE and its coupled structures. Curvature converts this in-plane stress into a normal restoring force, while stress also transmits deformation between neighbouring regions.

The measured dilation between the pre– and post-perturbation shapes fixes the overall response magnitude, which our model aims to reproduce. With *f*_ext_ = 0, the model predicts how this response is distributed by the initial geometry and background effective stress. Candidate constraints (*f*_ext_ ≠ 0), redistribute the same total expansion differently along the contour, producing distinct predictions for the final shape. The same calculation yields the local NE strain, which will later be used to predict NPC dilation. See **Supplementary Note** for more details.

We first tested this framework on an ellipsoidal approximation of the nucleus. We tracked the shape of nuclei, and their three semi-axes, before and after submitting cells to either hypo– or hyperosmotic shocks. The vertical axis (perpendicular to the coverslip) showed the largest response (**Fig. 1d**). To predict this axial response, we reduced the continuum equation of our model to a local force balance at the three poles of the fitted ellipsoid. We predicted how the semi-axes of each nucleus should change length, imposing only the measured change in nuclear volume. Assuming identical effective in-plane tension, the model already provided a good prediction of axial deformation (**Fig. 1e**), indicating that much of the anisotropic response along the different axes arises from geometry alone. Agreement with experiment improved further when the effective directional tensions were allowed to differ along the different axes (**Fig. 1f**, see Methods).

Interestingly, this fitted anisotropy in tensions correlated with nuclear shape, with more oblate nuclei showing an increased ratio between vertical and horizontal tensions (**Fig. 1g**). At this stage, this could be explained by a vertical compressive force or by a lateral tensile force, as both would increase the tension ratios and generate a more oblate (flatter) nucleus. Further, the data do not uniquely distinguish whether the tension anisotropy reflects changes in applied forces or in anisotropic material properties (such as stiffness).

To distinguish between the roles of forces and material properties, we investigated a thin slice through the apex of an average nucleus (**Fig. 1h**). The workflow for generating these average shapes and its synthetic validation is shown in **Supplementary Fig. 1a-g**. Instead of solving the equations for only three points on an ellipsoid, we numerically solved them for all points on the average contour, thereby computationally inflating/deflating the iso-osmotic one (**Fig. 1h**). Geometry alone (i.e., assuming constant isotropic effective tensions) again reproduced the overall tendency for stronger expansion along *z*, but systematic mismatches remained particularly near the apex (**Fig. 1h**), where experimental profiles were particularly flat (**Supplementary Fig. 2a),** and therefore deviated from the simulated profiles (**Fig. 1h**). Allowing effective anisotropic tension to vary along the contour yielded an excellent profile match with the hypo/hyper-osmotic condition (**see Supplementary Fig. 2b,c**). However, the fitted tension profile was highly localized with sharp spatial variations (**Fig. 1i and Supplementary Fig. 2b,c**) that are unlikely to reflect matching variations in NE material properties. Alternatively, changes in effective tension can be indicative of external forces. To test this, we introduced a single spring constant constraint over the nuclear apex, representing an external constraint consistent with the action of a contractile actomyosin structure over the nucleus (often associated with an actin cap^17^). Consistently with this, HeLa cells indeed show an actin structure over nuclei (**Fig. 1j**). Remarkably, this approach already reproduced the contour **(Fig. 1k, Supplementary Fig. 2d),** despite being far simpler than a rapidly varying effective tension field, with only two effective parameters: the total contour length and the spring constant. Of note, an equivalent model where actomyosin was assumed to pull from the sides rather than compress from the top led to far worse contour residuals (**Supplementary Fig. 2e**). Overall, our results point to a localized apical mechanical constraint as the dominant feature shaping the osmotic response and redistributing deformation towards the nuclear equator.

Having identified spatially patterned mechanical resistance across the nuclear surface, we next asked whether this heterogeneity has functional consequences at the level of individual nuclear pore complexes (NPCs). NPCs are embedded within the nuclear envelope and regulate nucleocytoplasmic exchange, making them a natural site at which local mechanical state could be coupled to biological function. Consistent with this idea, previous work has shown that NPCs can dilate in response to mechanical perturbations, including osmotic shocks^12,18,19^ and substrate stiffness^11^. We therefore used stochastic optical reconstruction microscopy (STORM) to examine NPC architecture at nanoscale resolution (**Fig. 2a**). To probe potential conformational changes across distinct regions of the NPC, we imaged three complementary markers: ELYS, an outer-ring scaffold nucleoporin detected by immunolabelling; Nup62, an inner-ring nucleoporin visualized in a C-terminally GFP-tagged HeLa cell line using a nanobody, and Mab414, an antibody recognizing multiple FG-Nups that form the permeability barrier within the central channel of the pore (**Fig. 2b**)^20,21^. Imaging was performed on the basal side of nuclei in cells grown on glass coverslips, yielding fields of view containing hundreds of NPCs (**Fig. 2c-e**). We then developed an analysis pipeline to identify individual pores and quantify the fluorescence distribution of each marker relative to the NPC centre (**Supplementary Fig. 3a-c**). Averaging across pores recovered the expected eightfold symmetry for ELYS and Nup62 (**Fig. 2f**), whereas Mab414 remained centrally enriched. Also as expected, Nup62 and ELYS peaked at progressively larger radial positions (**Fig. 2g**). Even though label positions could not be exactly mapped within the NPC structure, experimentally measured positions largely coincided with those predicted by simulations carried out using the known NPC structure (Fig. 2h). Importantly, simulations also confirmed that the detected signal for Nup62 is dominated by the 16 inner ring copies rather than the 8 outer cytoplasmic ring copies (**Fig. 2h**).

**Fig. 2.**
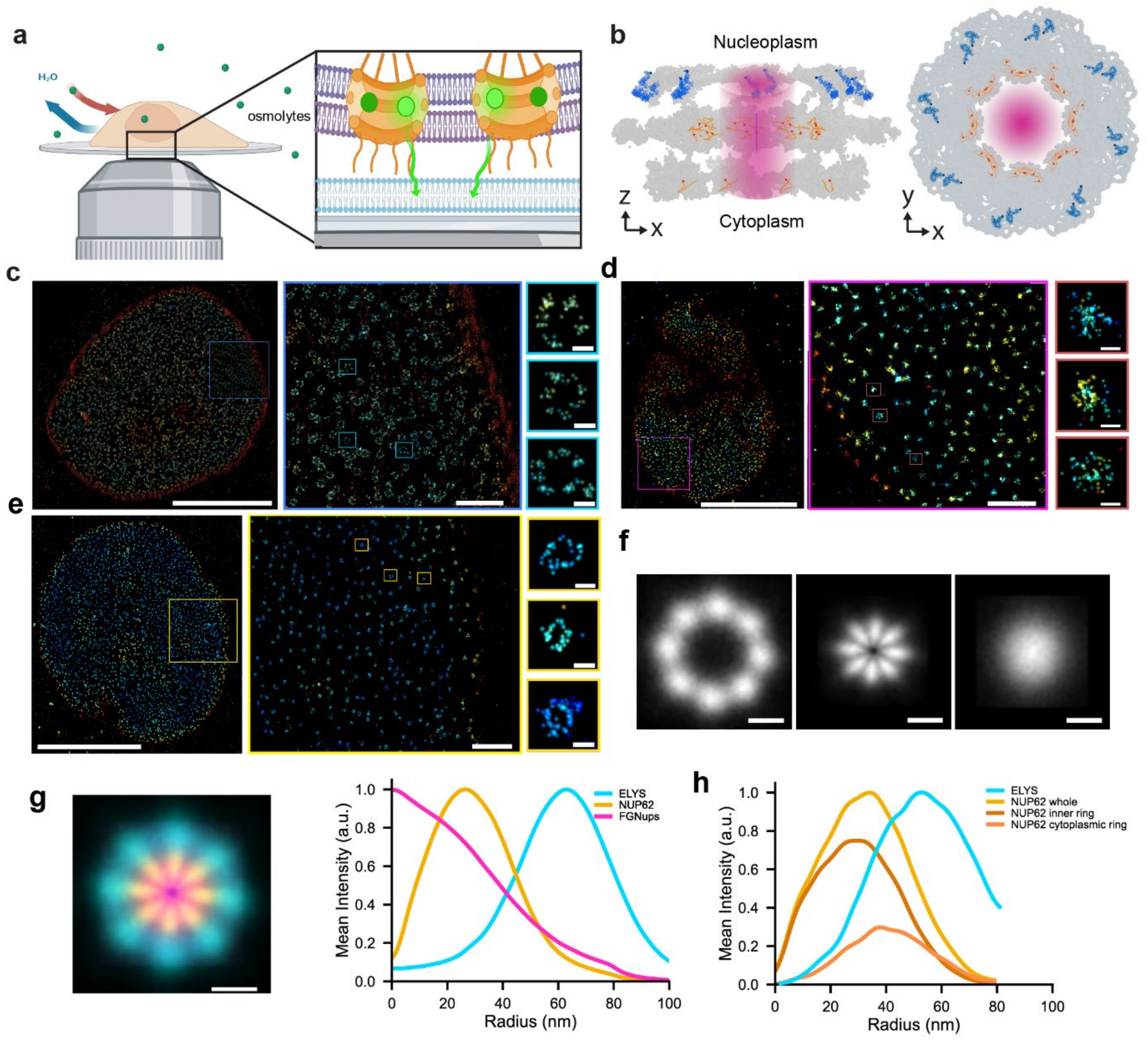
Super resolution imaging resolves individual NPCs with ELYS, NUP62 and FG-nucleoporin labels. **a**, Schematic of the imaging assay and nucleoporin labelling strategy. b, Cartoon of a nucleopore complex highlighting the position of the individual nucleoporins (ELYS – blue, Nup62 – gold, FG-nups magenta) c-termini are indicated by a sphere. **c-e**, Representative STORM image of a nucleus labelled for ELYS (c), FG-nups (d), and Nup62 (e) with zoomed-in views of individual NPCs. Scale bars, 5 um in the whole-nucleus view and 500 nm in zoomed-in views. **f**, Single-channel average NPC images for ELYS, NUP62 and FG-nucleoporins (2,039/5,408/3,447 NPCs for ELYS/NUP62/FG-nucleoporins from 2/4/3 nuclei, respectively). **g** Channel-coloured average NPC image and radial intensity profiles for ELYS, NUP62 and FG-nucleoporins, showing distinct outer-ring, central-channel and FG-domain distributions. **h**, Structure-based simulation replicating mean-intensity distribution of the labels used in the experiments.

From the experiment data for each marker of each individual NPC, we computed three main readouts: its labelled diameter *d*_label_, its average distance to neighbouring NPCs (*d_NPC_*_−*NPC*_, illustrated in **Supplementary Fig. 3d-g**), and its location within the nuclear surface, quantified as the distance from the ellipsoid centroid (*ρ_NPC_*) (**Fig. 3a**). While imaged nuclear surfaces were largely flat (**Supplementary Fig. 4 a-e**), we nonetheless checked as a quality control that *d*_label_ does not depend on the angle of the nucleopore on the reconstructed nuclear surface (**Supplementary Fig. 4f-k**).

**Fig. 3.**
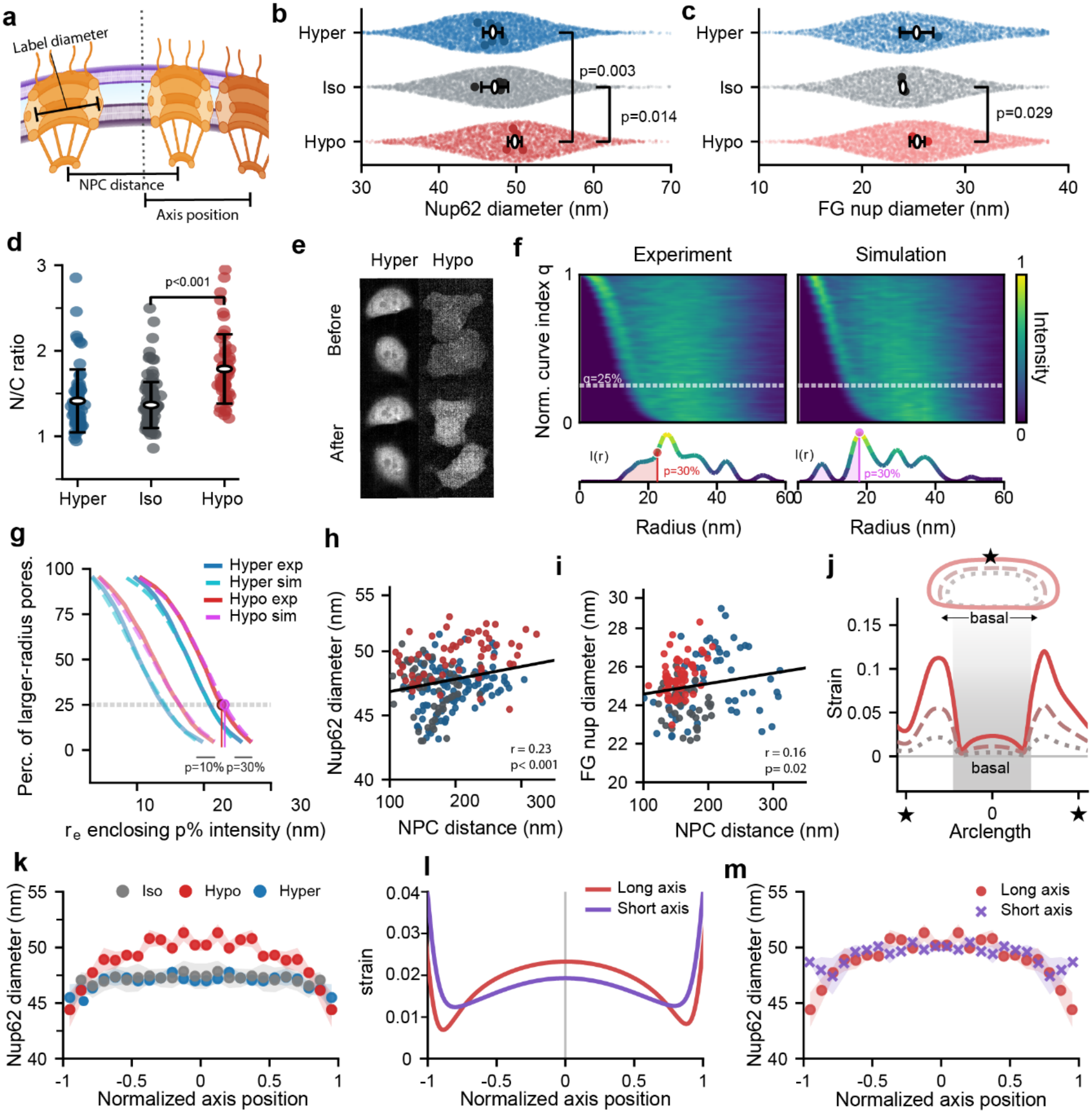
Hypo-osmotic nuclear deformation changes NUP62 diameter in a geometry-dependent manner according to predicted NE strain. **a**, Illustration of parameters extracted from the super resolution, single-NPC measurements: (i) the labelled diameter, (ii) the distance of next-neighbour NPCs, and (iii) the NPC position in reference to the visible nuclear centre. **b**, NUP62 diameters under osmotic shock conditions (5,994/5,408/3,735 NUP62-labelled NPCs from n=7/4/4 nuclei in hyper/iso/hypo conditions, respectively; one-sided Mann-Whitney U tests). **c**, FG-nucleoporin diameter under osmotic shock conditions (3,324/3,447/4,986 FG-nucleoporin-labelled NPCs from n=4/3/4 nuclei in hyper/iso/hypo conditions, respectively; one-sided Mann-Whitney U tests). **d**, Sencyt nuclear/cytoplasmic ratio in the same osmotic conditions (n=60/113/53 nuclei for hyper/iso/hypo conditions, respectively; one-sided Mann-Whitney U tests). **e,** Examples of Sencyt intensity in nuclei before and after osmotic perturbation. **f**, left, Heatmap where each horizontal line shows the max-normalized, color-coded NUP62 intensity vs. radius distribution *I*(*r*) for a measured NPC. The normalized curve index (vertical axis) orders the NPCs from those localized closest (q=1) to furthest (q=0) to/from the NPC centre. The *I*(*r*) curve at normalized curve-index 0.25, *r_e_* marks the radius at which 30% of the curve intensity is enclosed (n=3,434 experimental NPC profiles; one line per NPC). Right, Monte-Carlo simulation generated heatmap of the intensity distributions and one example curve at the same normalized curve index as in f, left (n=3,434 simulated profiles). **g**, Quantification of the heatmaps as survival curves displaying the radius *r_e_* required to enclose a given percentage of the total intensity as a function of the percentage of NPCs showing larger radii. Survival curves are shown for *p* =10%, 30%, for the Hyper– and Hyposmotic condition, for the experiment and the simulation. The dots mark the marked radii in f. **h**,**i**, NUP62 diameter (h) and FG-nucleoporin diameter (i) plotted against local NPC-neighbour distance. Each dot is the average from 30 local NPCs. For NUP62, n=105/60/57 dots; for FG-nucleoporins, n=57/45/60 dots in hyper/iso/hypo conditions, respectively. Pearson’s *r* is found to be 0.23 (95% CI, 0.10-0.35) and 0.16 (95% CI, 0.01-0.31). **j**, Model-predicted strain along the nuclear contour for different (interpolated) expansion magnitudes. **k**, Nup62 diameter resolved along the normalized nuclear long axis. Across all nuclei (4/3/4), individual bins contain 87-695/85-632/30-430 NPCs for hyper/iso/hypo conditions, respectively. **l**, Predicted material strain along the long and short nuclear axes. **m**, Long– and short-axis NUP62 diameter profiles after hypoosmotic deformation. Across all hypotonic nuclei, individual bins contain 30-430 NPCs along the long axis and 30-494 NPCs along the short axis.

To test how these structural readouts respond to mechanical perturbation, we quantified NPCs in control cells and after hyper– or hypo-osmotic shock. For ELYS, the mean diameters *d*_ELYS_ were not affected by osmotic shocks (**Supplementary Fig. 5a**), consistent with previous structural data, showing that the outer ring of the NPC scaffold is almost unaffected by NPC dilation^12^. In contrast, nup62 showed larger diameters in hypo-osmotic shocks, consistent with dilation of the inner ring (**Fig. 3b**). On average, this increase was of 2.9 nm, comparable to the 4.7-nm expansion of the opposing inner-ring-spoke diameter observed under hypo-osmotic shock in *D. Discoideum*^18^, although smaller than the 12-nm difference in inner-channel diameter between constricted isolated and dilated in-cellulo human NPCs^22^. Again, consistently with the lack of dilation of the outer ring, nup62 data filtered to analyze only points outside of the central 40 nm no longer exhibited this dilation (**Supplementary fig. 5b,c**). NPCs labelled with Mab414 likewise displayed increased diameters under hypo-osmotic shock, indicating that dilation of the inner ring is accompanied by an expanded FG-Nup-occupied region within the central channel (**Fig. 3c**). For both nup62 and FG nups, hyper-osmotic shocks did not significantly affect diameters, suggesting that NPCs could not be constricted further (**Fig. 3b,c**). As expected, dilated NPCs affected nucleocytoplasmic transport, increasing the nuclear localization of the nucleocytoplasmic transport reporter Sencyt^13,23^ upon hypo-osmotic shock (**Fig. 3d,e**). Consistently, with NPC diameter measurements, Sencyt was unaffected upon hyper-osmotic shock.

The reported nucleus-level diameters are twice the mean expectation radius of the NPCs imaged in each nucleus, of approximately 800–1200 pores within the accessible nuclear-envelope patch. In contrast to electron microscopy studies, which resolve only a small number of NPCs per cell across many cells, our approach reveals a per nucleus distribution of NPC radii, which is broad, in agreement with previous reports^19^. This broad distribution is consistent with the expected pattern of variability in dSTORM measurements, as shown in a survival curve analysis comparing experimental and simulated NPC intensity distributions (**Fig. 3f,g**). This analysis also distinguishes clearly hypo versus hyper-osmotic experimental distributions, which were closely reproduced by simulations. Although constrained only by NUP62 intensity profiles, the Monte Carlo fit recovered a ring size consistent with the whole-NUP62 radial peak in the structure-based simulation (**Fig. 2h**, methods). From hyper– to hypoosmotic conditions, this approach based on intensity distributions inferred a 4.5-nm increase in ring diameter, even larger than the 2.8 nm increase obtained from the experimental nucleus-averaged expectation diameters (**Fig. 3f,g**).

We next asked if this variability in the dilation of NPCs was related to their spatial positioning. To assess this, we first reasoned that NPCs may also be used as fiducial markers in the nuclear envelope, and that therefore areas submitted to high mechanical tension should undergo larger deformations (strains) and exhibit higher inter-pore distances *d_NPC-NPC_*. These higher distances should thus correlate with larger diameters *d*_label_, something which was clearly observed for both the nup62 (**Fig. 3h**) and the mab414 markers (**Fig. 3i**). Second, we assessed the relationship between tension, NPC dilation, and NPC position within the nucleus. Based on the theoretical framework above, we describe the nuclear shape change after osmotic shock as the combined effect of an isotropic pressure that drives expansion and an additional apical resistance. Even if only pressure was involved, this would already generate stretch along the nucleus surface, because a curved surface changes its local length when it expands along its normal. Since curvature varies across the nucleus, this geometric contribution to strain is spatially heterogeneous. In addition to isotropic pressure, the envelope is mechanically confined at the basal side by the substrate-facing layer and at the apical side by actin or other perinuclear structures. Sliding of the membrane relative to these boundaries is expected to be hindered by frictional coupling, for example through molecular linkers such as nesprins^10^. To account for this, we include tangential membrane displacements, which do not affect overall nuclear shapes but redistribute deformation along the envelope and introduce an additional shear-related contribution to the strain fields (see supplementary note).

Focusing on the basal side where we carried out experimental NPC measurements (**Fig. 2a**), the theoretical predictions show two main characteristics (**Fig. 3j**). First, strain is lower at the basal sides than at the equatorial region, because deformation is constrained at the bottom and redistributed to the less confined equatorial region. Second, within the constrained zones dilation is relatively strongest at the centre of the basal region and decreases toward the edges This effect reflects both geometry and frictional coupling. Flatter regions offer less resistance to pressure-driven deformation and can stretch more than neighbouring regions, while frictional coupling redistributes this stretching along the envelope. The latter gives rise to shear lag: resistance to tangential sliding transfers load over a finite distance, causing strain to build progressively away from the contact rim and producing the strongest strain suppression near the contact boundary^24^. Notably, the spatial variations in strain are amplified as the nuclear volume increases, as in hypoosmotic conditions (**Fig. 3j**).

Within the experimentally observable, flat basal patch, nup62-labelled NPC radii followed the trends predicted for NE strain: decreased radius with increasing distance from the nuclear surface centre, and amplified variations in cells under hyper-osmotic shocks (**Fig. 3k**). Interestingly, spatial variations in NPC diameter (∼6 nm) were larger than the overall effect of osmotic shocks on average diameter (∼3 nm). Further, our theory also predicts larger spatial variations in strain along the long rather than the short horizontal axis of the nucleus, due to different curvatures (**Fig. 3l**). This prediction was also verified experimentally (**Fig. 3m**).

Next, we studied the effect of mechanical stimuli other than osmotic shocks. Contractility from the actomyosin cytoskeleton is known to flatten the nucleus due to applied forces through the LINC complex and actomyosin^10,17^, and our cells indeed exhibited an actin cytoskeletal structure around nuclei (**Fig. 1j**). To study its effect, we applied a previously described drug cocktail^23,25^ by which we disrupted myosin contractility with blebbistatin, and simultaneously prevented unintended nuclear flattening by unopposed actin polymerization by inhibiting actin branching with the Arp2/3 inhibitor CK666. In these conditions, cells lost the perinuclear actin structure (**Fig. 4a**) and exhibited more rounded nuclei (**Fig. 4b**). Confirming that this shape change can be understood by a compressive actomyosin confinement, our modelling pipeline was able to transform an average cross section of the drug condition into that of the control condition by adding a confinement to the source contour through a spring constant(**Fig. 4c**), following the same approach used in fig. 1k. Under these conditions and in the experimentally observable basal patch, the model predicts that the compressive actomyosin force should reduce strain (**Fig. 4i**). Accordingly, experimental *d*_label_ were larger in actomyosin disrupted cells than in control cells (**Fig. 4d**). FG-Nup measurements were in line with this (**Supplementary Fig. 6a**).

**Fig. 4.**
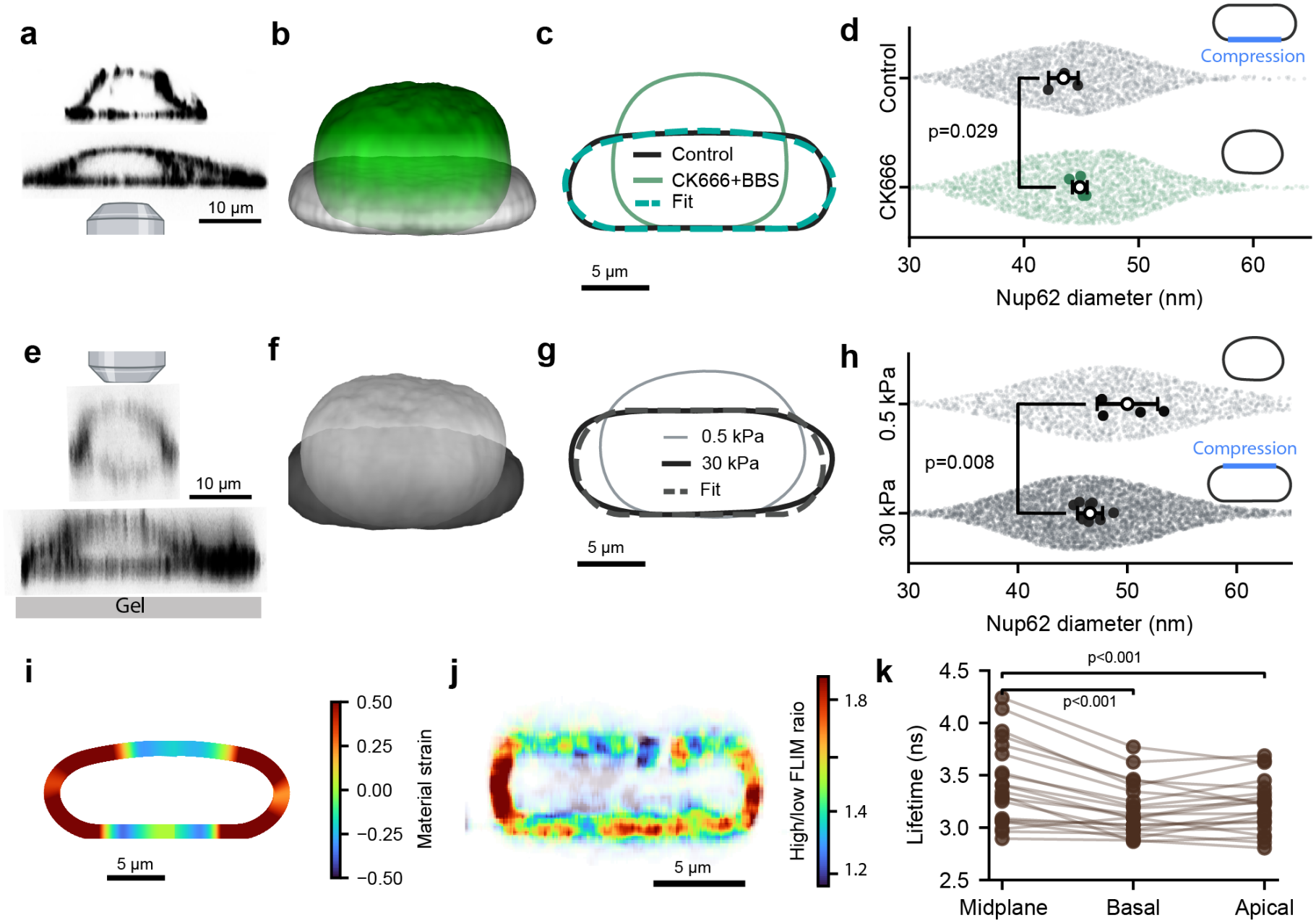
Mechanical perturbations change nuclear shape, membrane tension and NPC diameters according to model predictions. **a**, Confocal images of actin-stained nuclei with and without CK666+blebbistatin (BBS) perturbation. Both confocal and STORM images were obtained from the bottom. **b**, Three-dimensional rendering of the average nuclear shape of control and perturbation. (Averages from 75/32 nuclei for control/perturbation across three independent experiments.) **c**, Contours from b, as well as simulation result of apically compressing the area-matched CK666+BBS-treated contour to reproduce the control shape. Scale bar, 5 um. **d,** NUP62 diameter in control and CK666/BBS-treated cells (2,486/2,816 NPCs from n=3/4 nuclei for control/CK666+BBS, respectively). Nucleus cartoon indicates imaged area in blue, where compression is predicted in control case. **e**, Confocal images of actin-stained nuclei on soft (0.5 kPa) and stiff (30 kPa) substrates. Confocal and STORM images were obtained from the top. **f**, Three-dimensional rendering of the average nuclear shape on soft and stiff substrates. (Averages from 29/32 nuclei for soft/stiff substrates across three independent experiments.) **g,** Contours from f, as well as simulation result of apically compressing the soft substrate contour. Scale bar, 5 um. **h**, NUP62 diameter from cells on soft and stiff substrates (2,184/5,423 NPCs from n=4/8 nuclei for soft/stiff substrates, respectively). Nucleus cartoon indicates imaged area in blue, where compression is predicted in stiff case. **i**, Local material strain calculated from changes in corresponding contour-segment lengths for the apical confinement transformation in c. **j,** Representative FLIM ratio signal map of a nuclear membrane cross-section from an isolated, compressed nucleus labelled with Flipper-TR. The signal was calculated from the relative intensities of a low-lifetime channel corresponding to lifetimes of 2.6–3.0 ns and a high-lifetime channel corresponding to lifetimes of 3.0–3.4 ns. Scale bar, 5 µm. **k,** Paired mean fluorescence lifetimes measured at the midplane, basal plane and apical plane of compressed isolated nuclei labelled with Flipper-TR. Lines connect measurements from the same nucleus. Data represents n=21 nuclei. Statistical significance was assessed using a paired one-sided Wilcoxon signed-rank test.

We then studied another highly relevant physiological mechanical stimulus, substrate stiffness. To this end, we developed a protocol to grow cells on polyacrylamide elastic gels of different stiffness, fix them, and mount them upside down on top of a coverslip through which dSTORM imaging could be performed (**Fig. 4e**). As expected, and similarly to the drug cocktail, cells on stiff gels exhibited a more prominent actin structure over nuclei, and less rounded nuclei, than cells on soft gels (**Fig. 4f**). This could be modelled by adding a compressive apical force (**Fig. 4g**). In this case, the experimentally observable patch is apical rather than basal, but the model predicts the same trend of reduced strain (and therefore NPC diameters) in the stiff case with the compressive actomyosin cap. This trend was experimentally validated (**Fig. 4h, Supplementary Fig. 6b**).

Our finding of smaller pores on stiffer substrates appears counterintuitive on first sight, particularly since we previously reported the opposite trend^11^. However, it is readily explained by the predicted spatial tension distribution: much of the dilation is expected to occur in the more curved, less constrained lateral regions of the nucleus, which are accessible in transmission electron microscopy sections (as measured in our previous work) but not in dSTORM microscopy. We addressed this further through two approaches. First, we checked that the Sencyt reporter was more localized in the nucleus in stiff rather than soft substrates as expected (**Supplementary Fig. 6c**). This shows that nucleocytoplasmic transport is increased on stiff substrates as previously described^13^, suggesting that the global effect of stiffness is pore dilation rather than compression. Second, we plotted model predictions of nuclear membrane strain, which indeed showed that most of the surface away from the central apical/basal patches is stretched rather than compressed (**Fig. 4i**). Finally, we implemented a method to directly measure nuclear membrane tension along the entire nuclear contour using the established Flipper-TR fluorescent membrane tension sensor^26^, in which low/high fluorescence lifetimes measured with Fluorescent Lifetime Imaging Microscopy (FLIM) report on low/high lipid bilayer tension. We performed measurements on isolated nuclei, as Flipper probes cannot be targeted specifically to the NE in live cells without high interference from the endoplasmic reticulum. We reproduced apical compression in isolated nuclei by using a parallel plate compression device^27^. We first imaged vertical cross sections of nuclei (**Fig 4j**) and examined the spatial distribution of the lifetimes using a phasor plot. which spatially maps the distribution of high versus low lifetimes. As predicted, apical and basal areas exhibited lower fluorescence lifetimes compared to lateral ones. To further quantify this, we recorded 2D FLIM images of the basal, apical and mid planes of these compressed isolated nuclei, and calculated their lifetimes using a bi-exponential fitting^28^ (**Supplementary Fig. 7**). Confirming the trend, fluorescence lifetimes for the midplane were higher than for the apical and basal planes (**Fig. 4k**). Notably, this spatial tension pattern persisted even in isolated nuclei, demonstrating that the nuclear envelope can maintain pronounced tension differences in the absence of the cytoskeleton.

## DISCUSSION

Our results establish nuclear geometry as a mechanically informative observable rather than a purely morphological descriptor. We and others have previously linked nuclear shape to mechanosensitive events such as the nuclear localization of the transcriptional regulator YAP^11,29–31^, treating nuclear shape as a passive consequence of force. Other work has correlated nuclear shapes and spatial features to NPC localization^32–34^, and recent work using pan-expansion microscopy showed different NPC apparent diameters in the basal and apical nuclear surfaces^19^. Going beyond these correlations, our framework uses nuclear shape to infer how curvature and boundary constraints generate a spatially patterned effective mechanical state across the nuclear envelope. This creates a multiscale bridge from micron-scale nuclear geometry to nanoscale NPC architecture. It also provides a common framework for distinct perturbations, including osmotic shocks, cytoskeletal contractility and substrate stiffness, allowing them to be interpreted within a shared mechanical description.

Rather than converging to a single pore state, NPCs within the same nucleus span a broad range of radii, consistent with previous work^19^ and indicating that multiple conformational states coexist in parallel across the nuclear surface. This variation follows the spatially patterned mechanical trends predicted by our framework, consistent with a contribution from large-scale nuclear-envelope mechanics. However, spatial trends do not account for the full breadth of the observed NPC radius distribution, as seen for instance in the spread of the graphs correlating NPC diameter to NPC-NPC spacing (Fig. 3). The remaining spread likely reflects experimental noise but also additional local determinants of pore conformation, including direct mechanical coupling through proteins tethered to the lamina or cytoskeleton, or other nanoscale structural heterogeneities at the nuclear envelope. NPC structure should therefore be understood as the result of both a spatially patterned nuclear mechanical state and superimposed local sources of variability.

Notably, this spatial patterning accounts for larger variations than overall changes between mechanical conditions, with 6 nm for instance across the basal patch versus 3 nm for the means between osmotic shock conditions. By considering our main findings, this small mean effect is in fact to be expected: upon a hypo-osmotic shock, the resulting nuclear envelope expansion will be minimal at the basal patch accessible to dSTORM, due to the counteracting compressive effect of actomyosin. At the same time, clear global trends remain across perturbations. This includes dilation of the inner scaffold ring, an expansion of FG-nup organization within the central channel, and overall changes in nucleocytoplasmic transport.

Our framework uses effective tension as a coarse-grained description of the in-plane mechanical state of the nuclear envelope, which we harness to identify the boundary constraints acting upon it. Rather than representing a direct readout of membrane tension or any single material component, it captures the load carried and transmitted by the membranes, lamina and chromatin attachments, while frictional coupling constrains its tangential redistribution. The resulting spatial mechanical heterogeneity, and its correspondence with local NPC dilation, indicate that the nuclear envelope is laterally constrained rather than free to relax uniformly. Indeed, if the envelope behaved as a laterally diffusive membrane, local deformation would dissipate and sustained spatial gradients in effective tension would be difficult to maintain. Such resistance is biologically plausible given the crowded architecture of the double membrane, the high density of NPCs, and multiple couplings to the lamina, chromatin and cytoskeleton. This establishes an analogy to the plasma membrane, where tension gradients are also enabled by its coupling to the underlying actin cortex^35,36^. Importantly, measurements on isolated nuclei indicate that the cytoskeleton is not strictly required to sustain these spatial differences. While cytoskeletal structures define major boundary conditions in intact cells, coupling of the envelope to the lamina and chromatin appears sufficient to maintain substantial tension gradients across the nuclear surface within the time of observation.

More broadly, our work suggests that the nuclear envelope should be viewed not as a passive boundary, but as a spatially patterned mechanical interface whose state biases the state of mechanosensitive structures such as NPCs. This perspective reverses the usual interpretation of nuclear shape. Rather than viewing geometry only as the outcome of force, we show that it can be used together with boundary constraints to determine where transport-relevant NPC dilation is favored, while local molecular and structural factors broaden this response. Because the same framework unifies several perturbations within a common description, it offers a general strategy for linking micron-scale geometry to nanoscale organization. Similar geometry-based frameworks could therefore be extended to other curved organelles regulated by mechanical forces, such as mitochondria^37^ or the endoplasmic reticulum^38^, where shape may also provide predictive information about local mechanical state and its structural consequences.

## ACKNOWLEDGEMENTS

We thank E. Coderch, M. Purciolas, N. Mateos, T. Tzori, and Y. Hazan for technical support. We acknowledge funding from the Spanish Ministry of Science and Innovation (PID2022-142672NB-I00 to P.R.-C., PID2023-147711NB-I00 to M.F.G.-P.), the European Research Council (grant 101097753 MechanoSynth to P.R.-C., Adv788546 NANO-MEMEC to M.F.G.-P., Adv-883739 Epifold to X.T.), the Generalitat de Catalunya (2021 SGR 01425 to P.R.-C. and X.T., 2021 SGR01450 to M.F.G.-P.), the prize ‘ICREA Academia’ for excellence in research (P.R.-C.), Fundació CELLEX (M.F.G.-P.), Fundació Mir-Puig (M.F.G.-P.), and the BIST Ignite Programme grant from the Barcelona Institute of Science and Technology (A.-L.L.R, J.T., P.R.-C. and M.F.G.-P.). G.F. further acknowledges the funding of the Marie Sklodowska Curie Action (grant agreement 101206469) and the ‘la Caixa’ foundation (ID 100010434), with fellowship code(LCF/BQ/PI25/12100006). IBEC and ICFO are recipients of a Severo Ochoa Award of Excellence from MINCIN.

## AUTHOR CONTRIBUTIONS

Conceptualization: G.F., I.A., P.R.-C.; Methodology: G.F., M.M.J., A.-L.R., T.A., A.A., J.R.; Software: G.F., T.A., R.E., B.R., J.R.; Validation: G.F., M.M.-J., A.-L.-R.; Formal analysis: G.F., M.M.-J., A.-L.R., M.G-A.; Investigation: G.F., M.M.-J., A.-L.R., A.A., C. P., M.G.M., I.G.-M.; Resources: W.Z., J.T., X.T., J.E., M.G.-P., J.R.; Writing – original draft: G.F., M.M.-J., P.R.-C.; Writing – Review and editing: G.F., M.M.-J., Al.-L-.R., X.T., J.E., M.G.-P., B..R., J.R., I.A., P.R.-C.; Visualization: G.F., M.M.J., A.-L.R.; Supervision: J.R., I.A., P.R.-C.; Funding acquisition: G.F., X.T., J.E., M.G.-P., B.R., J.R., I.A., P.R.-C.

## MATERIALS AND METHODS

The complete theoretical derivations and computational implementations used to analyse nuclear geometry, infer effective tension, compare mechanical boundary conditions and calculate spatial strain fields are provided in the Supplementary Note.

## CELL CULTURE AND REAGENTS

HeLa Kyoto wild type (HK WT, S. Narumiya (Kyoto University, Kyoto, Japan), RRID: CVCL_1922) and Genome-edited HeLa with endogenous EGFP tagging of nup62 were described previously^39^. They were created by C-terminal tagging of Nup62 in the HK WT parental cell line (HK WT, S. Narumiya (Kyoto University, Kyoto, Japan), RRID: CVCL_1922) using the CRISPR/Cas9 method. Cells were cultured in high-glucose Dulbecco’s Modified Eagle’s Medium (DMEM; Thermo Fisher Scientific, Cat no. 11960) containing 4.5 g/L d-glucose supplemented with 10% FBS (FBS, Thermo Fisher Scientific, Cat no. 10270-106), 2 mM L-glutamine and 100 µg ml−1 penicillin and streptomycin (Pen Strep Glutamine, Thermo Fisher Scientific, Cat no. 10378-016) and 1 mM sodium pyruvate (Thermo Fisher Scientific, Cat no. 11360070). In all experiments, cells were gently washed with PBS, trypsinized (Trypsin-EDTA [0.05%], phenol red, Gibco, Cat no. 11590626, and resuspended in their corresponding medium. Cells were centrifuged and seeded on PAAg (see next section) 4h prior to live imaging or fixation and subsequent staining. All cell cultures were routinely checked for mycoplasma contamination.

## CELL PERTURBATIONS

To alter nuclear loading, we employed three different perturbations:

OSMOTIC SHOCKS. Hyperosmotic and hypoosmotic shock conditions were applied for 20 min before fixation. For hyperosmotic treatment, a 1.5× hypertonic solution was prepared by dissolving D-mannitol in Milli-Q water to 96.9 g *L*^−1^ (1098 mosmol kg^−1^); 1 mL of this solution was added to 500 µL of culture medium in the dish well. For hypoosmotic treatment, a 1.5× hypotonic solution was prepared in Milli-Q water containing 132 mg CaCl_2_ and 82.33 mg MgCl_2_ in 500 mL, and 1 mL of this solution was added to 500 µL of culture medium. In both cases, cells were incubated for 20 min and fixed in an osmotically matched fixative prepared from 4 mL of the corresponding 1.5× shock solution, 1.1 mL of 2× PBS and 900 µL of 16% PFA.

MYOSIN-II AND ARP2/3 INHIBITION. For the combined treatment with CK666 (Arp2/3 inhibitor) and blebbistatin (myosin II inhibitor) perturbations, cells were trypsinized, resuspended in 100 µl of adequate cell culture medium and seeded on fibronectin-coated coverslips in 6-well cell culture dish plates with 50 µM final concentration of the non-muscle myosin II inhibitor blebbistatin (BBS, Sigma-Aldrich, Cat no. B0560) and the Arp2/3 inhibitor CK-666 (Sigma-Aldrich, Cat no. SML0006). Cells were incubated for 2.5h and then fixed.

POLYACRYLAMIDE GEL SUBSTRATES. To vary extracellular stiffness, cells were cultured on fibronectin-coated polyacrylamide gels. Polyacrylamide gel (PAAg) substrates were polymerized following a described recipe^40^ and coated using a protocol adapted from the literature^41^. Gel polymerization was performed by mixing 40% acrylamide (Cat no. 1610146) with 2% Bis-acrylamide (Cat no. 1610143) at specific ratios to meet the desired Young’s modulus stiffness (described in Oria et al., 2017) with 2% v/v 0.2 μm in diameter carboxylate-modified beads fluorescent at different wavelengths (FluoSpheresTM, Thermo Fisher Scientific, 365/415 nm Cat no. F8805; 660/680 nm Cat no. F8807), 0.5% v/v ammonium persulphate (APS, Sigma-Aldrich, Cat no. A3678), and 0.05% N,N,N′,N′-Tetramethyl ethylenediamine (TEMED, Sigma-Aldrich, Cat no. 1107320), in PBS. Then 22 μl of the mix were placed between two coverslips, the upper always being –for this volume–of 18 mm in diameter and was polymerized at room temperature for 45 minutes. After that, substrates were soaked in PBS, and the upper coverslip was gently removed with the help of a needle or sharp tweezers.

Substrate functionalization was done using a solution containing 10% v/v 0.5M HEPES (pH 6) (Sigma-Aldrich, Cat no. H3375), 0.1% v/v 2% Bis-Acrylamide, 0.3% v/v of a 10mg/ml N-hydroxysuccinimide solution in dimethyl sulfoxide (NHS, Sigma-Aldrich, Cat no. 130672), 1% v/v of a 5mg/ml Irgacure in 70% EtOH (IrgacureTM 2959, BASF), and 0.0012% v/v Di(trimethylolpropane)tetra-acrylate (Sigma-Aldrich, Cat no. 408360) in milliQ water. The solution was placed on the gels and illuminated with UV light for 5 minutes. After exposure, gels were rinsed with 25mM HEPES (pH 6) and twice more with PBS. Substrates were then incubated with 10 μg/ml of fibronectin (Thermo Fisher Scientific, Cat no. 33016015) in PBS overnight at 4°C.

## TRANSPORT MEASUREMENTS

Sencyt transport was quantified as the nuclear-to-cytoplasmic fluorescence ratio after osmotic-shock or substrate-stiffness perturbation. First– and last-time-point comparisons used a one-sided Mann–Whitney test with the prespecified hypothesis (*N*/*C*)_hypo_ > (*N*/*C*)_hyper_. For substrate stiffness, values from the 0.5– and 30-kPa columns were compared by a one-sided Mann–Whitney test with the prespecified hypothesis (*N*/*C*)_stiff_ > (*N*/*C*)_soft_.

## IMMUNOSTAININGS FOR CONFOCAL IMAGING

To visualise the cortical actin at diffraction-limited resolution, cells where fixed and labelled for actin and DNA. Cells were fixed with 4% paraformaldehyde for 10 min at RT and rinsed thrice with PBS. Cells were then permeabilized with 0.1% Triton X-100 (Sigma Aldrich) for 5min and blocked with 0.5% fish gelatin (Sigma-Aldrich) for 1h. To label actin, Phalloidin-Atto 565 (Sigma-Aldrich, cat. No. 94072) was added diluted 1:50 in the 0.5% fish gelatin blocking solution for 1h. To label nuclei, Hoechst (Invitrogen) was added diluted 1:2000 in the blocking solution for 5 min. Samples were then washed thoroughly and imaged with a Zeiss LSM900 inverted confocal microscope equipped with a 63x 1.4NA oil immersion objective.

## AXIAL DILATION MEASUREMENT OF NUCLEI

To determine how nuclear geometry changed across the three osmotic conditions, we quantified nuclear height along the z-axis together with the two principal in-plane axes. For this, cell nuclei were stained with 5 μg/mL Hoechst (Invitrogen, Cat no. H3570) (1:1000) and imaged by confocal microscopy using the Olympus IXplore SpinSR10 microscope. Live z-stack images were acquired with the 60x objective (60x/1.42 UPLXAPO, WD: 0.15 mm, Olympus) and with a step size of 0.5 µm before and after the osmotic shock. Individual nuclei were segmented from the 3D image stacks using a pre-trained pixel classifier in Labkit. Segmented nuclei were labeled in the z-axis as individual 3D objects using MorphoLibJ. For each nucleus, a 3D bounding box was fitted and the z-extent was calculated as the difference between the maximum and minimum z coordinates of the bounding box. To determine the in-plane nuclear dimensions, the labelled 3D image was maximum projected along z and a 2D ellipse was fitted to each projected nuclear object. The x– and y-values were then taken from the fitted ellipse parameters. These values are reported as ellipse radii, that is, semi-axis lengths rather than full axis lengths. For osmotic-shock experiments, axis assignment was matched between the first and second frame using the ellipse orientation values.

## IMMUNOSTAININGS FOR STORM IMAGING

To resolve distinct NPC domains by dStorm, ELYS, Nup62-EGFP or FG-nucleoporins were labelled with target-specific Alexa Fluor 647. Unless otherwise indicated below, cells were fixed using 4% v/v paraformaldehyde (16% PFA, Aname Microscopia Electronica, Cat no. 15710-S) in PBS for 10 minutes, washed thrice with PBS, and permeabilized and blocked for 45 minutes at room temperature in 0.1% Triton X-100 (Thermo Fisher Scientific, Cat no. HFH10) in wash buffer (1.6% v/v Gelatin from cold water fish skin, Sigma-Aldrich, Cat no. G7765 in TBS 1X). Samples were rinsed once with wash buffer before antibody incubation. Primary and secondary antibody incubations were followed by three PBS washes (5 min each). Hoechst 33342 (Thermo Fisher Scientific, H3570) was used as a nuclear counterstain. The samples were then transferred to the GLOX + MEA imaging buffer described below.

## ELYS

ELYS was labelled with a rabbit anti-AHCTF1/ELYS antibody (Sigma-Aldrich, HPA031658). Cells were double-fixed with 2.4% (w/v) formaldehyde and subsequently quenched with NH_4_Cl before the common permeabilization and blocking procedure. The primary antibody was diluted 1:200 in wash buffer and incubated for 1.5 h. After washing, samples were incubated with Alexa Fluor 647 goat anti-rabbit IgG (Invitrogen, A21245) diluted 1:100 for 1 h.

## NUP62-EGFP

For NUP62 measurements, HeLa cells carrying an endogenous C-terminal EGFP tag at NUP62 were labelled with a directly conjugated anti-GFP nanobody (FluoTag X4 anti-GFP-AF647; NanoTag, N0304-AF647-L). Following fixation and permeabilization/blocking, the nanobody was incubated overnight at 4°C at 1:250. Because the fluorophore was directly coupled to the nanobody, no secondary antibody was used.

## FG-NUCLEOPORINS

FG-nucleoporins were labelled with mAb414 (Anti-Nuclear Pore Complex Proteins Mouse Antibody; Abcam, ab24609), which recognizes multiple FG-repeat nucleoporins in the central channel of the nuclear pore complex. mAb414 was used at 1:200 for 1.5 h at room temperature, followed by three 5-min PBS washes. Samples were then incubated with Alexa Fluor 647 goat anti-mouse IgG (H+L) secondary antibody (Invitrogen, A21236) at 1:200 for 1 h at room temperature before the final washes and counterstaining.

## SUPER-RESOLUTION MICROSCOPY SETUP & ACQUISITION

To acquire 3D single-molecule localization data from the upper or lower nuclear envelope, we used an astigmatic dSTORM microscope. The custom three-dimensional multicolour SMLM microscope used for all dSTORM acquisitions was built and operated as previously described^42^. For this study, an additional multimode fibre^43^ was used to increase the 638-nm irradiance and shorten acquisition times, particularly for samples on PAAg.

## IMAGING BUFFER AND BUFFER STABILITY OVER TIME

To enable Alexa Fluor 647 photoswitching and minimize refractive-index mismatch during imaging a GLOX buffer was supplemented with MEA and glycerol (n = 1.406; verified using a Digital Refractometer ORF 1RS, Kern® Optics). GLOX + MEA refractive index matched contained 50 mM of Tris/HCl pH 8, 10 mM of NaCl, 10% (w/v) D-glucose, 44,3% (v/v) glycerol 85%, 500 µg ml−1 of glucose oxidase (Glucose oxidase from Aspergillus niger, Sigma-Aldrich, Cat no. G7141), 40 µg/ml of glucose catalase (Catalase from bovine liver, Sigma-Aldrich, Cat no. C3155) and 35 mM of MEA in H_2_O. Upon sample mounting of cells on glass the chamber in the sample holder was filled with 1 ml of freshly prepared index matched GLOX+MEA buffer and sealed with parafilm to avoid the presence of air bubbles and of oxygen that that would interfere with effective photoswitching through the course of the acquisition. pH of the buffer was measured directly before and after the experiment using indicator paper (MQuant®, Merck, Cat no. 1009543 for pH 6.5–10.0).

## 3D STORM CALIBRATION

To convert the camera coordinates to physical coordinates (x and y) and determine the axial coordinate (z), the effective pixel size and astigmatic three-dimensional point spread function were calibrated using immobilized fluorescent beads (TetraSpeck™ Microspheres, 0.1 µm, fluorescent blue/green/orange/dark red, Thermo Fisher Scientific, Cat no. T7279). Beads were diluted in 360 µl H_2_O, mixed with 40 µl 1 M MgCl_2_ and incubated for 5 minutes on a 24 mm in diameter coverslip to allow for immobilization on the surface of the coverslip. Then, the volume was replaced with an index matched solution (59,26% (v/v) glycerol 85% in H_2_O) and about 10-15 positions with clearly spaced beads were defined. The beads were imaged through a cylindrical lens (f = 1000 mm; Thorlabs, Cat no. LJ1516L1-A) to introduce astigmatism and allow 3D SMLM data acquisition. Z stacks (−1.2 to 1.2 µm, with a 10-nm step size) of the beads were acquired using the same filters as used in the experiment (676/37). The accurate PSF was then computed using the Super-resolution Microscopy Analysis Platform (SMAP)^44,45^ available at github.com/jries/SMAP.

## STORM DATA ACQUISITION

3D images of the upper nuclear region (for cells cultured on PAA gels) or the lower nuclear region (for cells cultured on glass) were acquired using a camera exposure time of 30 ms. Immediately before acquisition, the region of interest was cropped to approximately 108 x 108 pixels. Continuous 638-nm illumination excited Alexa Fluor 647 and drove most fluorophores into the dark state. Pulses of 405-nm light were then used to reactivate a sparse subset of fluorophores, and the activation-pulse duration was adjusted during the acquisition to maintain an approximately constant, optimal density of localizations per frame. Images were acquired until all fluorophores were bleached which typically needed less than 20.000 frames thanks to the high laser intensity irradiations allowed by the multimode setup.

## LOCALIZATION RECONSTRUCTION AND EXPORT

dSTORM data analysis was performed using previously published algorithms^46^ and the SMAP software^44,45^. Astigmatic 3D SMLM data were fitted by maximum-likelihood estimation using the experimentally derived 3D point-spread function from bead calibration, with x, y and z position, photon number and background as free parameters. Localizations were grouped and drift-corrected in x, y and z by redundant cross-correlation^44^. Persistent localizations detected within 30 nm in consecutive frames were merged into a single event by calculating photon-weighted x, y and z coordinates and summing photon and background counts. Localizations were retained when their lateral localization precision was 0-30 nm. For localization fitting, the SMAP dynamic factor was set to 1.5 and the effective camera pixel sizes were set to 0.123 µm in x and 0.117 µm in y. Super-resolved images used for NPC diameter and shape analysis were rendered from the filtered localizations in SMAP using histogram rendering, with pixel intensity weighted by photon count, normal colour mode and a greyscale lookup table. A cell grid was generated in the SMAP ROI Manager and grid elements not overlapping the nucleus were removed. High-resolution cell images were exported as TIFFs with a sampling of 1 nm per pixel and a 5,000-nm field of view; low-resolution whole-file overview images were exported in parallel to map each high-resolution tile to its position on the nucleus. For analyses using axial position, localizations were rendered with intensity mode set to normal and colour mode set to z, using an inverted greyscale lookup table and a colour range of –450 to 450 nm. Lateral and axial localization-precision filters were 0-30 nm and 0-45 nm, respectively. Z-coded cell TIFFs were exported using the same ROI grid.

## SINGLE-PORE DETECTION

Individual Nup62 and FG-Nup labelled nuclear pores were detected and their size quantified in two stages: image processing identified pore centres, and radial analysis of the underlying signal yielded pore-size metrics. Due to differences in noise levels, gel images were pre-binarized by setting pixels above 2 to 255, whereas osmotic-shock images were processed without this pre-binarization. The cropped image was dilated once with a 5 × 5 kernel; intensities below 40 (osmotic-shock profile) or 2 (gel profile) were removed; and the remaining signal was blurred with a 91 × 91 Gaussian kernel. Otsu thresholding was followed by morphological opening with a 15 × 15 kernel for two iterations and a second 5 × 5 dilation. Connected components of 1,700–16,000 pixels were retained, and their centroids were merged by single-linkage hierarchical clustering with an 80-pixel distance threshold. A 160 × 160-pixel patch was extracted around each merged centre, and patches with integrated cluster-image intensity below 10 were discarded. For geometric quantification, cumulative intensity was measured in concentric circular regions (radii 1–69 pixels) centred on each detected pore. The resulting radial intensity-density profile was normalized and smoothed, and the expectation radius was calculated as its intensity-weighted mean. Expectation radii were calculated over radius bins 0–39 for NUP62 and 0–19 for mAb414; pore diameter was defined as twice the expectation radius.

## PORE LABEL RADIUS QUANTIFICATION

To estimate pore size from the radial signal, we first computed for each pore a cumulative intensity profile and the corresponding cumulative area profile over concentric circular regions centred on the pore. From these, we calculated a radial intensity-density profile by taking the discrete derivative of cumulative intensity with respect to cumulative area, *D*(*r*) = Δ*I*/Δ*A*, which corresponds to the mean signal contribution of successive annular shells. To reduce the influence of absolute signal amplitude, this derivative profile was normalized to its maximum value for each pore. The normalized derivative profile was then smoothed using a centred rolling mean with a window of 5 radial bins (corresponding to 5 nm). The expectation radius was calculated from this smoothed derivative profile as an intensity-weighted mean over a restricted radial interval, using bins 0 to 39:

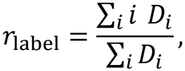

where *D_i_* denotes the smoothed, normalized derivative value at radial bin *i*. Pores with total signal below the minimum threshold were excluded; in the present implementation this threshold was set to 0, such that all pores with defined profiles were retained. This procedure emphasizes the radial position at which signal is concentrated and reduces bias from the monotonic growth of the cumulative intensity curve.

## NPC AVERAGING

To compare the recurrent NPC architecture across pores, individual pore images were rotationally aligned. To that end, regions of interest containing a single pore (“cutouts”), were recentred by least-squares circle fitting and rotationally aligned to their eightfold intensity pattern. For each pore, the angular intensity distribution was sampled in 36 equal sectors and fitted with an eight-period cosine function. The phase of this fit was used to rotate the cutout so that one fitted intensity maximum lay at a common reference angle; because of the NPC’s eightfold symmetry, orientations are equivalent modulo 45°. Rotated cutouts were normalized to equal total intensity, padded to a common size, and combined by pixel-wise averaging.

## TILE STITCHING AND PORE POSITIONING

To relate NPC properties to their position on the nucleus, high-resolution tile reconstructions were assembled into a common whole-nucleus coordinate system using a low-resolution overview image (containing the whole nucleus) exported from SMAP. For each dataset, cropped overview screenshots with and without the grid overlay were generated. The overview image with grid overlay was used to identify the contours and centres of the individual tiles, thereby defining the tile positions in the global overview coordinate system. The overview image without grid overlay was then used to fit an elliptical contour to the nucleus, used to identify the long/short axes of the nucleus along the horizontal plane. Pore coordinates from the individual high-resolution tiles were subsequently transferred into the common nuclear reference frame using the tile positions and the fitted ellipse. This yielded a stitched pore table together with the offset of the reconstructed nuclear centre and the scaled axes of the fitted ellipse. The combined pore map was then used to generate a whole-nucleus reconstruction and to visualize pore positions relative to the fitted nuclear contour. The coordinate transformation and its verification are illustrated in **Supplementary Fig. 3 a,b.**

## NPC ANGULAR QUANTIFICATION

To assign each NPC a position on the reconstructed nuclear surface, stitched pore coordinates were extended into three dimensions using the astigmatic imaging information (see above) and then converted into a smooth surface representation. This enabled pore-level quantification of nuclear surface orientation independently of the 2D tile layout. For each pore, the z-coordinate was obtained from the exported astigmatic reconstruction, in which grayscale intensity encoded axial position. The mean z-value at the pore position was used as the axial coordinate, yielding a 3D point cloud of stitched NPC positions across the nucleus. Points containing missing values were excluded before surface reconstruction. Surface normals were first estimated from the local neighbourhood of each point using a hybrid KD-tree search with a radius of 20 and a maximum of 30 nearest neighbours. A triangulated surface was then reconstructed from the point cloud using Poisson surface reconstruction with depth 15, simplified by quadric decimation to 15,000 triangles, and smoothed by five iterations of simple filtering. For each pore, the nearest vertex on the reconstructed mesh was identified and the normals of all faces connected to this vertex were calculated and averaged to obtain a local surface normal. The angular position of the pore on the nuclear surface was then quantified as the angle between this averaged surface normal and the z-axis, computed as *θ*= arccos[(**n** ⋅ **ẑ**)/∥ **n** ∥] and reported in degrees. For visualization, mesh vertex z-coordinates were clipped to the interval from –200 to 200 nm. See also **Supplementary Fig 4**.

## INTER NPC-NPC DISTANCE QUANTIFICATION

Inter-NPC spacing was quantified separately for each tile from the centre coordinates of the detected pores. For each tile, pore centres (*c_X_*, *c_Y_*) were used to construct a Delaunay triangulation, provided that the tile contained at least 20 detected pores. The triangulation simplices were decomposed into pairwise edges, and duplicate edges were removed after sorting node indices. Inter-NPC distances were then calculated as the Euclidean lengths of the unique Delaunay edges. Edge lengths from all analysed tiles were pooled for downstream analysis. This approach yields a local connectivity-based measure of pore spacing that captures nearest-neighbour relationships (see also **Supplementary Fig. 3d–g**).

## NPC CLUSTER DISTANCES AND DIAMETERS

For local diameter-versus-spacing analysis, pore centres were sorted lexicographically and the leftmost pore was used as a seed. A cKDTree selected that pore and its 29 nearest unassigned neighbours; the resulting 30 pores were removed and the procedure repeated, with any final incomplete group discarded. Within each group, unique Delaunay edges were calculated; the median edge length defined local NPC spacing and the mean expectation radius defined group pore radius. For balanced cross-condition plots, up to 15 groups per subcondition were selected across diameter tertiles using random seed 0.

## NUCLEI ISOLATION

To measure the tension of a nucleus under an apical load, intact nuclei were isolated and transferred into ionic buffers. For that, cells were trypsinised and centrifuged for 3min at 300RCF at 4°C, resuspended in ice-cold PBS and centrifuged again for 3min at 300RCF at 4°C. After incubation for 30min on ice in ice-cold hypotonic buffer (20mM HEPES, 10mM KCl, 2mM MgCl_2_), cells were homogenised using 13 strokes of a tight-fitting ice-cold Dounce homogeniser and centrifuged for 3min at 1000RCF at 4°C. Isolated nuclei were then resuspended in isotonic buffer (20mM HEPES, 150mM KCl, 2mM MgCl_2_) and seeded on poly-L-lysine-coated dishes (35mm, No. 1.5, 14mm Diameter, Mattek). Dishes were coated by incubating them in poly-L-lysine (Sigma Aldrich, cat. No. P4707) 1:10 in milliQ water for 15min, sterilised under UV light for 15min and washed thrice with PBS. Prior to experiments, isolated nuclei were incubated in low cation buffer (20mM HEPES, 5mM KCl, 300uM MgCl2) and 1µM Flipper-TR (Spirochrome, cat. No. SC020).

## GEOMETRICAL CONFINEMENT OF ISOLATED NUCLEI

To impose an apical confinement onto the isolated nuclei, coverslips with 3µm pillars were fabricated as previously described^27,47^. Briefly, a photomask with the desired geometry was used to produce a SU-8 resin silicon wafer with 3µm wells by photolithography in a clean room (MicroFabSpace, IBEC). Polydimethylsiloxane (PDMS) RTV615 (Momentive) with a ratio PDMS/crosslinker (A/B) of 10/1 (w/w) was poured on the wafer and plasma-activated glass coverslips (No. 1, 10mm Diameter, Deckgläser) were pressed on top. The mixture was cured in the oven for 30min at 95°C, the top PDMS was removed, and the coverslips were unmoulded. Prior to experiments, coverslips with 3µm pillars were plasma activated and incubated with PLLgPEG (20)-[3.5]-(2) (Alvéole) 0.5mg/ml for 30 min, washed with milliQ water and equilibrated in isotonic buffer. During experiments, isolated nuclei were confined to a 3µm height using a dynamic confiner (4DCell). Briefly, a coverslip with 3µm pillars was attached to a PDMS piston that was pressed down using a vacuum controller (LineUp Flow EZ n800mbar FLUIGENT).

## FLIM MICROSCOPY SET UP AND ACQUISITION

To quantify membrane tension in confined, isolated nuclei, fluorescence lifetime imaging microscopy (FLIM) was used in a commercial Abberior Facility Line microscope platform (inverted Olympus IX83, Abberior Instruments GmbH, Göttingen, Germany) equipped with an Olympus UPLXAPO60XO oil-immersion objective lens (60x magnification, numerical aperture NA = 1.42). Microscope control and image acquisition were managed by the Abberior Lightbox data acquisition software package. Flipper-TR probes were excited using a pulsed diode laser operating at 488 nm with an applied laser power of 5%. Fluorescence emission was collected in a spectral window of 575 ± 55 nm using time-gated avalanche photodiodes (APDs) natively configured for time-correlated single-photon counting (TCSPC). The TCSPC electronics were configured with a temporal acquisition rate (bin width) of 100 ps.

For spatial distribution tracking, two-dimensional (2D) XY confocal plane images were recorded at three distinct cellular heights: the basal plane, the midplane, and the apical plane. These XY images were acquired using a pinhole diameter of 0.61 Airy Units (au), a pixel size of 80 × 80 nm, a pixel dwell time of 50 µs, and 2 frame accumulations to maximize photon counts while preventing phototoxicity.

To visualize the vertical organization and membrane tension depth profiles, two orthogonal vertical cross-sections (XZ/YZ z-cuts) were selectively positioned across coordinates chosen directly by drawing to lines in the midplane XY reference scan. The vertical z-cuts were acquired under identical illumination conditions (5% laser power and 0.61 au pinhole) but with an increased pixel dwell time of 100 µs and 4 frame accumulations to optimize the signal-to-noise ratio along the axial axis. The spatial sampling resolution for the z-cuts was fixed at a pixel size of 80 nm in the lateral direction (X/Y) and 250 nm in the axial direction (Z).

Raw data were exported from the Abberior Lightbox software as uncompressed TCSPC lifetime data stacks containing the full temporal photon arrival information per pixel. These multidimensional data files were saved and transferred for subsequent comprehensive single-photon analysis.

## FLIM LIFETIME ANALYSIS

Quantitative analysis of the exported fluorescence lifetime decays was performed using the open-source FLIMJ plugin within Fiji/ImageJ. For each acquired image, a background correction was initially applied to remove dark counts and ambient noise. To analyse global membrane tension profiles across full frames, the “bin all pixels” option within FLIMJ was utilized to pool and average the photons from all valid pixels within the entire image field of view into a single high-signal global fluorescence decay curve. The resulting global decay curves were analysed via time-domain non-linear least-squares fitting using a bi-exponential decay model. Intensity-weighted average lifetimes *τ*_int_ were calculated from the fitted lifetime components 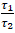 and their respective fractional amplitudes 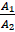 according to standard formulations^48^.

To evaluate spatial variations in membrane tension as a function of cellular topology, the calculated intensity-weighted lifetimes obtained from the three separate XY acquisition zones—the basal plane, the midplane, and the apical plane—were systematically compiled and compared. For the visual representation of spatial lifetime variations across the vertical profile of the cells, the native phasor plot functionality within the Abberior Lightbox software platform was employed. The raw photon arrival times of each pixel from the XZ/YZ z-cuts were mathematically transformed into coordinates in the sine/cosine frequency domain to generate a model-independent phasor distribution map. After exporting the raw tiff images separated by drawing a line through the data cloud between low and high lifetimes (2.6ns and 3.4ns) in FIJI, a ratio between the high and low lifetime intensities was calculated. This ratio was then plotted in a a graphical representation to map and highlight lifetime shifts occurring along the nuclear z-axis.

## SIMULATION OF THE EXPECTED RADIAL INTENSITY PROFILES OF NUP62 AND ELYS LABELS

To determine the radial fluorescence distribution expected from the geometry of the labels alone, we simulated STORM localizations around the Nup62 and ELYS copies of a single, undeformed human NPC with a Monte Carlo model of the following labelling chain: GFP, nanobody-dye, and localization error. We averaged the resulting radial intensity profiles over 1,000 simulated pores. All parameters were fixed by the structural model, the published Nup62 stoichiometry, published label dimensions and the localization precision of the setup.

### Nup62 stoichiometry and anchor positions

The human NPC contains 32 inner-ring copies of Nup62, four per spoke as part of the Nup62–Nup54–Nup58 channel nucleoporin heterotrimer^49,50^ and 16 cytoplasmic-ring copies, two per spoke as part of the Nup88–Nup214–Nup62 cytoplasmic filament nucleoporin complex, of which only one per spoke is resolved by cryo-electron tomography and present in the deposited model^51,52^. Specifically, anchor coordinates were taken from the integrative model of the human NPC in its dilated, in-cellulo conformation (PDB 7R5J)^53^. The model contains five Nup62 copies per spoke (residues 332–502): four in the inner ring and one in the cytoplasmic ring. To represent the native 32:16 stoichiometry with the 32 inner-ring and 8 cytoplasmic-ring anchors of the model, cytoplasmic-ring localizations were given twice the weight of inner-ring localizations. The simulated profile is therefore equivalent to that of a pore carrying all 32 inner-ring and 16 cytoplasmic-ring labels, assuming that the unresolved second cytoplasmic-ring copy of each spoke lies at the same radial position as the resolved one. Finally, the Cγ2 atom of Val502, the C-terminal-most modeled residue and the attachment point of the C-terminal GFP tag, was used as the anchor of each copy. Coordinates were centred on the eightfold symmetry axis of the assembly; inner-ring anchors then lie at radial distances of 33–35 nm and cytoplasmic-ring anchors at 44 nm.

### ELYS stoichiometry and anchor positions

For ELYS, one anchor per copy (two copies per spoke, 16 per pore) on the nuclear ring, at radial distances of 53–58 nm, was defined analogously as the centroid of Pro1005, the C-terminal-most modeled residue of each copy. The anti-ELYS antibody (HPA031658) was raised against residues 1534–1633 of the 2266-residue protein, which lie in the disordered C-terminal region beyond the modelled segment. The 579-residue chain from Pro1005 to the center of this region (residue 1584) was represented as an ideal chain in a *θ* solvent (Flory exponent ν = 0.5) with a persistence length *l*_p_ of 0.4 nm, as measured for unfolded polypeptides^54^, and a contour length *L* of 0.38 nm per residue. The end-to-end vector of such a chain is Gaussian with ⟨*R*²⟩ = 2*l*_p_*L*; the epitope position of each copy was therefore drawn, for every simulated pore, from an isotropic Gaussian centered on Pro1005 with s.d. 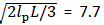 nm per axis (13 nm root-mean-square displacement). Steric exclusion by the scaffold and the nuclear envelope was neglected.

### Labelling chain

Each anchor was converted into one simulated localization by three successive displacements in the x,y-plane: (i) the GFP surface at which the nanobody binds was represented by a point 2.4 nm from the anchor, in a uniformly random in-plane direction, estimating the distance from the fusion point at one end of the 4.2 × 2.4 nm GFP β-barrel^55^ to an epitope on its side; (ii) the position of the Alexa Fluor 647 dye carried by the bound anti-GFP nanobody was drawn from an isotropic Gaussian centered on that point with s.d. 2.1 nm per axis, such that 1.96 s.d. = 4.1 nm, the approximate length of the nanobody^56^; (iii) the STORM localization error was added as an isotropic Gaussian with s.d. 15 nm, the localization precision of the experimental setup^57^. We note that the unmodelled C-terminal residues of Nup62 (503–522) and the fusion linker were not represented explicitly, as their contribution is negligible compared with the localization precision.

### Radial profiles and normalization

For each simulated pore, the distances of the localizations from the pore central axis were binned in 1-nm bins (0–79 nm). Bin counts were divided by 2πr (r ≥ 1 nm) to convert to intensity per unit area, and the profile of each Nup was divided by its maximum before averaging. For the inner-ring and cytoplasmic-ring components of Nup62, the maximal value of the whole Nup62 profile was applied. Profiles were averaged over 1,000 independently simulated pores. For display, the averaged Nup62 curves were divided by the maximum of the whole Nup62 curve and the ELYS curve by its own maximum, so that each label peaks at 1.

### Implementation

The simulation was implemented in Python 3.14. The code, the script for generating the radial profiles data (figures/fig2f/create_figure.py; random seed 0) and the plotted values are available at https://github.com/yalche/npc-antibody-simulation.

## SIMULATION OF VARIABILITY IN NPC RADIUS DETERMINATION

To test whether changes in NUP62 intensity profiles were consistent with altered NPC geometry, we fitted a single-ring Monte Carlo model jointly to hyperosmotic, isoosmotic and hypoosmotic data. Each simulated pore contained 40 localizations with uniformly distributed angles. Pore diameters followed condition-specific Gaussian distributions. Individual localizations were radially displaced from the ring by a shared Gaussian width of 9.33 nm, while uncertainty in determining the pore centre was represented by independent Gaussian displacements in x and y with a shared standard deviation of 8.34 nm. These broadening parameters could not be assigned uniquely to biological heterogeneity and technical measurement noise.

Simulated localizations were calculated at 0.5-nm sampling to reduce discretization artefacts and subsequently combined into 1-nm radial bins. Each profile was scaled to its maximum intensity before comparison. For every pore, we determined the distances enclosing 5%, 10%, 20%, 30% and 40% of the profile intensity within 40 nm. The resulting population distributions were displayed as survival curves, and the model was fitted by minimizing the mean-squared difference between experimental and simulated curves. The fitted mean NPC diameters ± modelled between-pore standard deviation were 62.36 ± 5.00 nm, 64.55 ± 4.16 nm and 66.87 ± 6.34 nm for hyperosmotic, isoosmotic and hypoosmotic conditions, respectively.

## STATISTICAL TESTING

The statistical test was selected according to whether observations were paired or independent. Wilcoxon signed-rank tests were used for repeated measurements of the same nuclei, whereas Mann–Whitney U tests were used for independent groups. Figure 1 was analysed using two-sided tests because it established the compression hypothesis. Subsequent tests of directional predictions derived from this hypothesis were one-sided. Figure 1. Changes in nuclear semi-axis lengths were assessed using two-sided Wilcoxon signed-rank tests on paired nuclei. Figure 2. The image-reconstruction and coordinate-transformation analyses were descriptive; no inferential tests were performed. Figure 3. NPCs were not treated as independent replicates. For each sample, 800 expectation-radius values were bootstrap-sampled with replacement using a fixed seed, and the resulting sample-level estimates were compared using one-sided Mann–Whitney U tests. The predicted order was hypo-osmotic > iso-osmotic > hyperosmotic for both NUP62 and Mab414 NPC diameters. Independent Sencyt groups were compared using one-sided Mann–Whitney U tests; paired time points from the same nuclei were compared using one-sided Wilcoxon signed-rank tests. The predicted positive association between local NPC spacing and diameter was tested against the one-sided alternative that the regression slope was greater than zero. Figure 4. NPC measurements were summarized and compared as in Figure 3. One-sided Mann–Whitney U tests evaluated the predictions that CK666 and BBS treatment increases NPC diameter relative to control and that local NPC diameter is greater on 0.5-kPa than on 30-kPa substrates. Sencyt ratios were tested in the predicted opposite direction, 30 kPa > 0.5 kPa. FLIM measurements at the midplane, basal and apical nuclear regions were compared using two-sided paired Wilcoxon signed-rank tests. Sample sizes are reported in figure legends.

