## Supplementary Information for "Nuclear geometry predicts local nuclear pore dilation through envelope tension"

### Supplementary Note | Paired-state shell mechanics of nuclear deformation

#### Biological question and continuum-mechanics strategy

Nuclear shape reflects both its intrinsic mechanics and the mechanical constraints imposed by surrounding cellular structures, but a static contour cannot separate these contributions. We therefore use a controlled osmotic perturbation to determine which features of nuclear deformation follow from the initial geometry, which reveal external cellular constraints, and whether the resulting local envelope strain predicts nuclear pore complex (NPC) dilation.

This question lies within the general continuum mechanics of curved shells. Forward models predict deformation from prescribed mechanics, loads and boundary conditions[1–4], whereas inverse models infer stresses compatible with measured shapes and specified loads and boundary conditions[5–9]. When both the in-surface stress and external constraints are unknown, one shape alone is insufficient. We therefore treat nuclear mechanics as a test of defined hypotheses rather than attempting an unrestricted reconstruction of stress and force, using the paired pre- and post-perturbation contours as additional information. The measured area change fixes the overall response magnitude, while the spatial contour change tests how that response is distributed. We compare a reference prediction with biologically motivated constraint hypotheses and ask which best reproduces the measured final contour.

Mechanically, a normal displacement $u$ changes the surface strain, while the concept of virtual work converts this kinematic change into incremental force balance about the measured, already pressurized and prestressed reference state. Together, these ingredients give the differential equation used throughout the manuscript:

$$\mathcal{L}_{g,T} = \Delta p + f_{\text{ext}}$$

Here, $\mathcal{L}_{g,T}$ is determined by the measured initial geometry $g$ and effective in-plane stress resultant, the tensor $T^{\alpha\beta}$; $\Delta p$ is the pressure increment, while $f_{\text{ext}}$ is the signed normal force or reaction generated by a cellular constraint that is represented explicitly. Curvature contributes a local normal restoring response, while the differential part of the operator couples neighbouring regions. Boundary and contact conditions enter as prescribed displacements or their reaction forces. Equation S4 below derives the explicit form of this operator from normal-offset geometry and virtual work.

##### From normal-offset geometry to incremental force balance

We now derive this equation for osmotic perturbations, for which the pressure difference across the nuclear envelope provides a controlled normal load. We denote the pressure increment relative to the measured reference state by $\Delta p$ and the resulting outward normal displacement by $u$. The reference nucleus is already pressurized and prestressed. Accordingly, the theory neither assumes a stress-free initial state nor infers its absolute prestress; it predicts the incremental deformation about an initially balanced configuration.

Let $S$ denote the measured reference nuclear surface. Its position vector is $r_0(\xi^1, \xi^2)$, where $\xi^1$ and $\xi^2$ are surface coordinates, and $n$ is the unit normal. We describe the perturbed surface by $r(\xi^1, \xi^2) = r_0 + u\, n$, where the normal displacement $u = u(\xi^1, \xi^2)$ may vary from point to point. The metric $g_{\alpha\beta} = \partial_\alpha r_0 \cdot \partial_\beta r_0$ determines local distances and area, whereas the curvature tensor $\kappa_{\alpha\beta}$ describes how the normal rotates along $S$. Greek indices label the two tangent directions and repeated indices are summed.

We write force balance through virtual work: for an infinitesimal displacement, pressure work must be balanced by the work required to strain the surface $S$:

$$\delta\Delta E = \int_S T^{\alpha\beta}\, \delta\varepsilon_{\alpha\beta}\, dA - \int_S p\, u\, dA. \tag{S1}$$

In Eq. S1, $\delta\Delta E$ is the first variation of the total energy change under a virtual displacement; equilibrium requires $\delta\Delta E = 0$ for every such displacement. $T^{\alpha\beta}$ is the same effective in-surface stress introduced above. $\varepsilon_{\alpha\beta}$ is in-plane strain, $p$ is normal load per unit area (pressure), and $dA$ is an area element on $S$. Equation S1 is the general force balance in virtual-work form[1,2].

The familiar scalar Laplace law follows only after imposing $T^{\alpha\beta} = Tg^{\alpha\beta}$ with uniform isotropic stress, uniform pressure and no additional boundary force. The normal balance then reduces to $p = T(\kappa_1 + \kappa_2)$ (or $p = \frac{2T}{R}$ for a sphere). We do not impose these restrictions. Instead, we require the strain generated by a spatially varying normal offset $u = u(\xi^1, \xi^2)$. It follows from $\varepsilon_{\alpha\beta} = \frac{1}{2}\left[g_{\alpha\beta}(u) - g_{\alpha\beta}\right]$. Using $n \cdot \partial_{\alpha r_0} = 0$, $n \cdot \partial_{\alpha n} = 0$ and the Weingarten relation $\partial_{\beta n} = \kappa_{\beta_{\gamma r_0}^{\gamma\partial}}$ gives Eq. S2.

$$g_{\alpha\beta}(u) = g_{\alpha\beta} + 2u\kappa_{\alpha\beta} + u^2\left(\kappa_\alpha^\gamma \kappa_{\gamma\beta}\right) + (\partial_\alpha u)(\partial_\beta u) \tag{S2}$$

Equation S2 separates two geometric contributions. Terms proportional to $u$ and $u^2$ describe stretching when a curved surface is displaced normally, whereas the gradient term $(\partial_\alpha u)(\partial_\beta u)$ accounts for neighbouring points moving by different amounts. According to differential geometry notation, raising one index means using the surface metric to put the curvature tensor into a form that maps one tangent direction onto another. This allows the two curvature factors in Eq. S2 to be multiplied and summed. For a constant normal offset $u(\xi^1, \xi^2) = t$, the gradient term vanishes and the area element becomes $dA(t) = (1 + 2Ht + Kt^2)dA$, where $H$ and $K$ are the mean and Gaussian curvatures. This is the classical parallel-surface, or Steiner, result.[10,11] Equation S2 is its spatially varying normal-graph counterpart and supplies the kinematics required for a non-uniformly deforming nucleus.

In this notation, lower-case $\delta$ denotes the infinitesimal variation used to test force balance, whereas upper-case $\Delta$ denotes a change relative to the measured reference state. Substituting the metric change (Eq. S2) into Eq. S1 then gives the incremental functional

$$\Delta E(u) = \frac{1}{2}\int_S T^{\alpha\beta}\left(u^2\left(\kappa_\alpha^\gamma \kappa_{\gamma\beta}\right) + (\partial_\alpha u)(\partial_\beta u)\right) + \int_S u\,(\kappa_{\alpha\beta}T^{\alpha\beta} - p)\,dA \quad \text{(S3)}$$

We write the normal load as $p = p_0 + \Delta p$. The measured reference state is already balanced, so its existing load satisfies $\kappa_{\alpha\beta}T^{\alpha\beta} = p_0$. This is the normal component of general surface force balance; it becomes the scalar Laplace expression only under the restrictions stated above. Subtracting the reference balance leaves $\Delta p$ as the load driving incremental deformation. Varying $u \rightarrow u + \mu\eta$, differentiating at $\mu = 0$ and integrating the gradient term by parts gives the Euler–Lagrange equation below. On a free closed surface the boundary term vanishes. At nuclear contacts, displacement constraints and their reaction forces are retained. Including any explicitly tested signed normal force $f_{\text{ext}}$, the resulting equation is

$$\mathcal{L}_{g,T}[u] \equiv T^{\alpha\beta}\kappa_\alpha^\gamma \kappa_{\gamma\beta}u - \nabla_\beta\left(T^{\alpha\beta}\,\partial_\alpha u\right) = \Delta p + f_{\text{ext}} \quad \text{(S4)}$$

Equation S4 is the explicit form of the operator $\mathcal{L}_{g,T}$ introduced above. The term $T^{\alpha\beta}\kappa_\alpha^\gamma \kappa_{\gamma\beta}u$ gives the local curvature-dependent restoring response, whereas $\nabla_\beta\left(T^{\alpha\beta}\,\partial_\alpha u\right)$ couples neighbouring regions through displacement gradients and spatial variation of $T^{\alpha\beta}$. It is therefore a second-order incremental equation on the surface. Normal-offset geometry determines how a trial displacement strains the surface, while force balance and the constraints determine how far each region moves.

With $f_{\text{ext}} = 0$, Eq. S4 provides the reference response determined by the measured geometry, effective stress and specified basal contact. Candidate forms of $f_{\text{ext}}$ represent distinct ways in which surrounding cellular structures could redistribute the same measured dilation. Below, we first derive the ellipsoidal-pole approximation used in Fig. 1, construct population-average shapes, and compare these constraint hypotheses on paired contours. Then, we calculate the resulting local envelope strain and add tangential shear transfer for Fig. 3. Finally, we apply the same constrained variational framework to apical confinement in Fig. 4.

### Theory and computational implementation for Figure 1.

#### Axis-specific dilation of an ellipsoidal nucleus

We first use an ellipsoid because it makes the geometric contribution transparent. At the three axis poles $(a, 0,0)$, $(0, b, 0)$ and $(0,0, c)$, the principal curvatures and axis extensions have simple expressions. For an ellipsoid under axis-aligned, reflection-symmetric loading, each pole is a symmetry point: the displacement has a local extremum there, so its first tangential derivatives vanish. This local approximation is most appropriate when the measured contour and loading remain close to the assumed ellipsoidal symmetry; deviations are treated by the full-contour calculation below. Under this approximation, the response at pole $i$ can be summarized by an axial compliance $c_i$: axial strain divided by the normalized pressure increment, equivalently the inverse of an effective axial spring constant. Dropping the gradient-coupling term reduces Eq. S4 to a local algebraic balance:

$$T_i\left(\kappa_{1,i}^2 + \kappa_{2,i}^2\right)u_i = \Delta p$$

It resembles Laplace because pressure is balanced by in-surface stress and curvature, but it is not the static Laplace equation: it governs incremental displacement from a prestressed reference state, and its restoring coefficient contains squared curvatures. $T_i$ is the locally isotropic value of $T^{\alpha\beta}$ at pole $i$; $\kappa_{1,i}$ and $\kappa_{2,i}$ are the principal curvatures there, and $u_i$ is the normal displacement. The reference-state value is $T_{0,i} = \frac{p_0}{\kappa_{1,i}+\kappa_{2,i}}$. We write $T_i = (1 + m_i)T_{0,i}$. For $i \in \{x, y, z\}$, $T_i \in \{T_x, T_y, T_z\}$ therefore denotes the three directional tensions $T_x$, $T_y$ and $T_z$, respectively. Equivalently, $1 + m_i = \frac{T_i}{T_{0,i}}$: $m_i$ is the fractional tension difference, not the tension itself. Axial strain is $\varepsilon_i = \frac{u_i}{\xi_i}$, and compliance is $c_i = \frac{\varepsilon_i}{\frac{\Delta p}{p_0}}$, where $\xi_i$ is the corresponding semi-axis length. Setting $m_i = 0$ gives the uniform-mechanics null model: all axes share the same reference mechanical rule, while their different curvatures and lengths generate different compliances. Allowing $m_i$ to vary asks whether the measured axis changes require an additional effective mechanical anisotropy. The resulting compliance is

$$c_i = \frac{\kappa_{1,i} + \kappa_{2,i}}{(1+\mathrm{m}_i)\left(\kappa_{1,i}^2+\kappa_{2,i}^2\right)\xi_i},$$

where $m_i$ is the fractional axis-specific modulation relative to the local isotropic reference-state stress.

We distribute the measured relative volume change, $\frac{\Delta V}{V}$, among the three axes according to their predicted compliances:

$$\varepsilon_i = \frac{\Delta V}{V}\frac{c_i}{c_a + c_b + c_c}.$$

The ellipsoid therefore supplies a minimal test of whether curvature alone can explain anisotropic nuclear dilation. To resolve how and where the approximation fails, we next retain the measured non-ellipsoidal contour and its explicit boundary conditions.

#### Construction of population-average nuclear shapes

To retain non-ellipsoidal features while suppressing cell-to-cell noise and the poorer axial resolution imposed by the confocal point-spread function, we generated condition-specific population-average nuclear geometries from the full three-dimensional fluorescence-intensity distributions. These mean shapes provide the reference and target contours for the paired deformation analysis.

For each labelled nucleus, $I(x, y, z)$ denotes the Hoechst intensity at voxel $(x, y, z)$. We calculated the total intensity $M_{000} = \sum I$ and the intensity-weighted centroid $r_{\mathrm{cen}} = (r_x, r_y, r_z)$, with $r_x = \frac{\sum Ix}{M_{000}}$ and analogous expressions for $r_y$ and $r_z$. Nuclear orientation and extent were obtained from the intensity-weighted second central-moment matrix $Q$:

$$
\mathrm{Q} = \frac{1}{M_{000}} \begin{pmatrix} \sum I(x-r_x)^2 & \sum I(x-r_x)(y-r_y) & \sum I(x-r_x)(z-r_z) \\ \sum I(y-r_y)(x-r_x) & \sum I(y-r_y)^2 & \sum I(y-r_y)(z-r_z) \\ \sum I(z-r_z)(x-r_x) & \sum I(z-r_z)(y-r_y) & \sum I(z-r_z)^2 \end{pmatrix},
$$

The matrix $Q$ is the covariance-like second moment of the Hoechst intensity cloud about $r_{cen}$ and avoids a hard segmentation boundary during alignment and scaling. Its eigenvectors give the three principal nuclear directions; its eigenvalues $\lambda_i$ give squared intensity spreads, so $\sqrt{\lambda_i}$ are the corresponding moment-derived spreads. For each condition, nuclei were rotated into their principal-axis frames and rescaled so that these three spreads matched the condition means. The Hoechst volumes were normalized to equal total intensity and averaged voxel by voxel. Reorientation and rescaling are shown in Supplementary Fig. 1a–e. Synthetic nuclei with prescribed non-ellipsoidal flattening confirm that this procedure recovers systematic shape deviations (Supplementary Fig. 1f,g).

#### Paired-contour reduction and effective-stress inference

Figure 1 compares deformation in an apex-crossing XZ section. We therefore restrict Eq. S4 to a narrow strip around this contour. If the normal displacement $u(s)$, curvature $\kappa(s)$ and effective in-surface stress $T(s)$ vary mainly with contour arclength $s$, and the stress is locally isotropic within the strip, Eq. S4 reduces to the one-dimensional incremental balance below. This is a reduction of Eq. S4, not an independent static shape law.Let $u(s)$ be the normal displacement from the reference contour, $T(s)$ the contour value of the same lumped effective in-surface stress introduced as $T^{\alpha\beta}$, $\kappa(s)$ the reference-contour curvature, and $\Delta p$ the spatially uniform pressure increment. The reduced balance is $-\frac{d}{ds}\left(T(s)u'(s)\right) + T(s)\kappa(s)^2u(s) = \Delta p$, where $T(s)$ is a one-dimensional reduction of the effective in-surface stress, $\kappa(s)$ is the local reference curvature and $\Delta p$ is the uniform pressure increment. The $\kappa^2 u$ term is the local curvature response, whereas the derivative term transfers the effect of displacement to neighbouring contour regions.

Inverting this relation to recover $T(s)$ is sensitive to pixel-scale contour noise because derivatives of displacement and curvature enter the equation. Without independently calibrated pressure, the scale of $T(s)$ and $\Delta p$ is also undetermined; we therefore report a relative effective-stress profile. We suppress noise-driven point-to-point jumps by penalizing the second derivative of $T(s)$ along arclength. A more detailed material model would prescribe how surface stress changes with strain—for example through a surface elastic law—and could include bending or shear. Such a model could supply a physical smoothing length, but it would require elastic parameters not measured here. We therefore use the minimal smoothness penalty $\lambda = 10^{-3}$.

The input consisted of paired nuclear contours before and after each perturbation. Contours were aligned and resampled at $N = 300$ equally spaced arclength positions. We projected each pointwise contour difference onto the outward normal of the reference contour to obtain $u(s)$, and calculated $\kappa(s)$ by finite differences with a floor of $10^{-4}\mu\mathrm{m}^{-1}$ in nearly flat regions. The integrated normal displacement was constrained to reproduce the measured change in enclosed area. A second-order Tikhonov-regularized least-squares fit (a generalized ridge penalty) returned the relative profile $T(s)$ together with a single spatially uniform, representing the global osmotic load. Multiplying both quantities by the same constant leaves the contour equation unchanged, so their common scale was fixed by setting the mean $T$ on the free arc to one. The basal $z$-defined contact band was pinned, so only the free contour was used for deformation and stress inference. Because $T(s)$ was allowed to vary, it acts as a diagnostic that absorbs force effects not assigned to an explicit contact elsewhere. Its variation can suggest loading regions, but it does not uniquely identify the underlying boundary force.

#### Forward inflation models with explicit boundary constraints

We next asked whether the spatial variation of $T(s)$ inferred above could instead be explained by a simple change in boundary loading while keeping the effective in-surface stress uniform. The uniform-mechanics null retained the measured reference contour, a uniform pressure increment, a uniform effective in-surface stress $T$ and basal pinning; its amplitude was fixed by the measured area change. It therefore predicts the strain variation generated by geometry and the stated boundary conditions under a common mechanical rule. For constant $T$, the contour equation becomes $-T\,\partial_s^2 u(s) + T\,\kappa(s)^2 u(s) + w(s)u(s) = \Delta p$, where $u(s)$ is normal displacement, $T$ is the uniform lumped in-surface stress, $\kappa(s)$ is reference curvature and $\Delta p$ is the uniform pressure increment. The coefficient $w(s)$ is zero except where additional local normal resistance is imposed.

In the null model, $w(s) = 0$ outside the pinned basal band. To test apical confinement, we introduced a cap near the nuclear apex. Within this band, normal displacement was opposed by a spring-like resistance,

$$w(s) = k_{N,\mathrm{top}}$$

for contour points inside the apical cap and $w(s) = 0$ elsewhere. This penalizes outward motion and represents compressive resistance at the nuclear top.

The variational formulation makes boundary conditions explicit. Prescribed contact or non-penetration can be enforced directly, as Lagrange multipliers supply the forces required to maintain those constraints. This permits basal attachment and apical confinement to be tested without assuming a detailed microscopic contact law; such a law would only be required to interpret the recovered reaction in molecular terms.

#### Numerical implementation and model comparison

Using the preprocessing specified above, including the curvature floor $10^{-4}\mu\mathrm{m}^{-1}$, we solved the inverse contour problem by constrained second-order Tikhonov-regularized least squares. The area constraint, pressure assumption and relative-stress normalization were those defined in the preceding section. With the measured area change fixing the deformation amplitude, the selected apical constraint has two effective controls: cap extent and relative resistance.

Uniform inflation, apical compression and lateral pulling were evaluated in the same contour coordinates and against the same measured target. The two external loading modes could reproduce similar nuclear extents but different full contours under inflation. We therefore fitted constraint location and strength by minimizing the root-mean-square normal contour distance. Apical compression reproduced the measured contour with smaller residuals than lateral pulling from both sides (Fig. 1k and Supplementary Fig. 2d,e). Compared with the freely varying effective-stress diagnostic, the apical model replaces an unrestricted spatial profile with one localized boundary constraint. The observed perinuclear actin structures ontop of the nuclei provide an independent biological reason to examine this case. We therefore use apical loading as the working model for the strain analysis in Supplementary Note 3, without claiming that it is the sole microscopic mechanism acting on the nucleus.

### Strain-field and shear-lag implementation for Figure 3

#### Geometric strain and tangential relaxation

So far, we have predicted the normal motion that sets the visible nuclear contour. Material can also slide along that contour. This tangential motion does not change the shape to first order, but it redistributes stretching along the envelope. We include it because an NPC would likely respond to the local strain of the material around it, which could be affected by the tangential redistribution.

The deformed contour is written as

$$\mathbf{r}_{\mathrm{new}}(s) = \mathbf{r}_0(s) + u(s)\mathbf{n}(s) + v(s)\mathbf{t}(s),$$

where $r_0(s)$ is the reference contour and $n(s)$ and $t(s)$ are its normal and tangent. $u(s)$ moves the contour normally and therefore sets its visible shape, whereas $v(s)$ moves material points along the contour without changing that shape. Strain measures the change in distance between neighbouring material points, so tangential sliding can move stretch from one region to another.

We aligned each closed contour to $z_{\mathrm{min}} = 0$, centred it laterally and sampled it at 500 equally spaced points. We solved normal motion and tangential sliding together. After each update, we rescaled the normal displacement so that the model reproduced the measured area change. A curvature floor of $10^{-4} \mu\mathrm{m}^{-1}$ avoided instability in nearly flat regions. Apical resistance was fitted by minimizing the root-mean-square contour mismatch using differential evolution (maximum 30 iterations, population size 10, seed 0).

Reference and target contours were aligned, oriented counter-clockwise and resampled at uniform arclength. For a reference segment of length $\ell_0$ and its deformed counterpart $\ell$, the geometric segment strain was $\frac{\ell - \ell_0}{\ell_0}$; node values were obtained by averaging adjacent segments. Signed arclength was anchored at the centre of the basal contact so that both apex-to-base branches used a common coordinate system.

Each basal or apical contact was represented by a dimensionless arclength mask $\chi(s)$: $\chi(s) = 1$ inside the prescribed contact band and $\chi(s) = 0$ outside, with sigmoid transitions at both edges. This defines a smooth contact region without introducing a discontinuity. Where contact blocks normal motion, its reaction drives material away from the contact centre and along the envelope towards both edges. Shear coupling resists and spreads this sliding. The tangential contribution to local strain is the spatial change in sliding, so the reported material strain was $\varepsilon_{\text{material}} = \varepsilon_{\text{geometric}} + \partial_s v$.

This construction is a shear-lag model. Away from the contact-driven source term and for approximately constant coefficients, tangential balance reduces to $K_s {\partial_s}^2 v - k_T v = 0$, where $K_s$ is the in-plane envelope stiffness and $k_T$ is the local shear-coupling stiffness. Thus $v \propto e^{-|s|/\ell_s}$ with transfer length $\ell_s = \sqrt{\frac{K_s}{k_T}}$. Increasing in-plane stiffness spreads contact-induced sliding and strain farther, whereas increasing shear coupling localizes them. We solved the full driven balance numerically and checked force balance after every solution. Parameters were held fixed between conditions within each panel; the long- and short-axis comparison used identical material and contact parameters, so its differences arose from contour geometry.

### Apical-compression implementation for Figure 4

#### Average contours and area matching

Figure 4 tests changes in mechanical boundary conditions rather than an osmotic pressure step. We therefore compare area-matched condition-average contours and use hard, non-penetrating flat plates for both the contractility inhibition and substrate-stiffness comparisons. Each test asks whether the specified contact change can account for the remaining shape difference and its NPC-accessible strain pattern.

Condition-average XZ contours were generated from the aligned three-dimensional nuclear intensity distributions using the procedure described above. For each comparison, the source contour was first scaled isotropically so that its enclosed cross-sectional area matched the measured target area. The model therefore tested whether a change in boundary conditions could account for the remaining shape difference.

#### Hard flat-plate contact model

For each comparison, the area-matched source contour was resampled to 260 nodes and horizontal plates were placed at the upper and lower limits of the measured target contour. Contour points could move until they contacted a plate but could not cross it. These hard non-penetration conditions and the fixed target area were imposed directly as constraints. Their Lagrange multipliers give the corresponding plate-reaction forces within the reduced model.

Each comparison used one measured source contour. To reduce sensitivity to numerical initialization, the constrained sequential least-squares optimizer was run from several initial displacement guesses derived from that same contour; the admissible solution with the lowest objective was retained. Agreement with the measured contour was quantified by the curve-to-curve root-mean-square distance. The same flat-plate formulation is used for CK666 treatment (Fig. 4c) and the substrate-stiffness comparison (Fig. 4g).

#### Geometric strain and reaction-based shear strain

Local contour strain was calculated from the relative change in corresponding segment lengths between the area-matched source and optimized contour. Plate reaction forces from the hard-contact solution were converted into preferred tangential sliding, and the shear-lag balance described in Supplementary Note 3 was solved where tangential redistribution was included. The resulting local material strain is the quantity compared with NPC dilation at the experimentally accessible nuclear surface.

#### Software implementation

The analyses were implemented in Python using NumPy and SciPy, with routines for contour alignment, spline resampling, curvature evaluation, constrained optimization and force-residual checks.

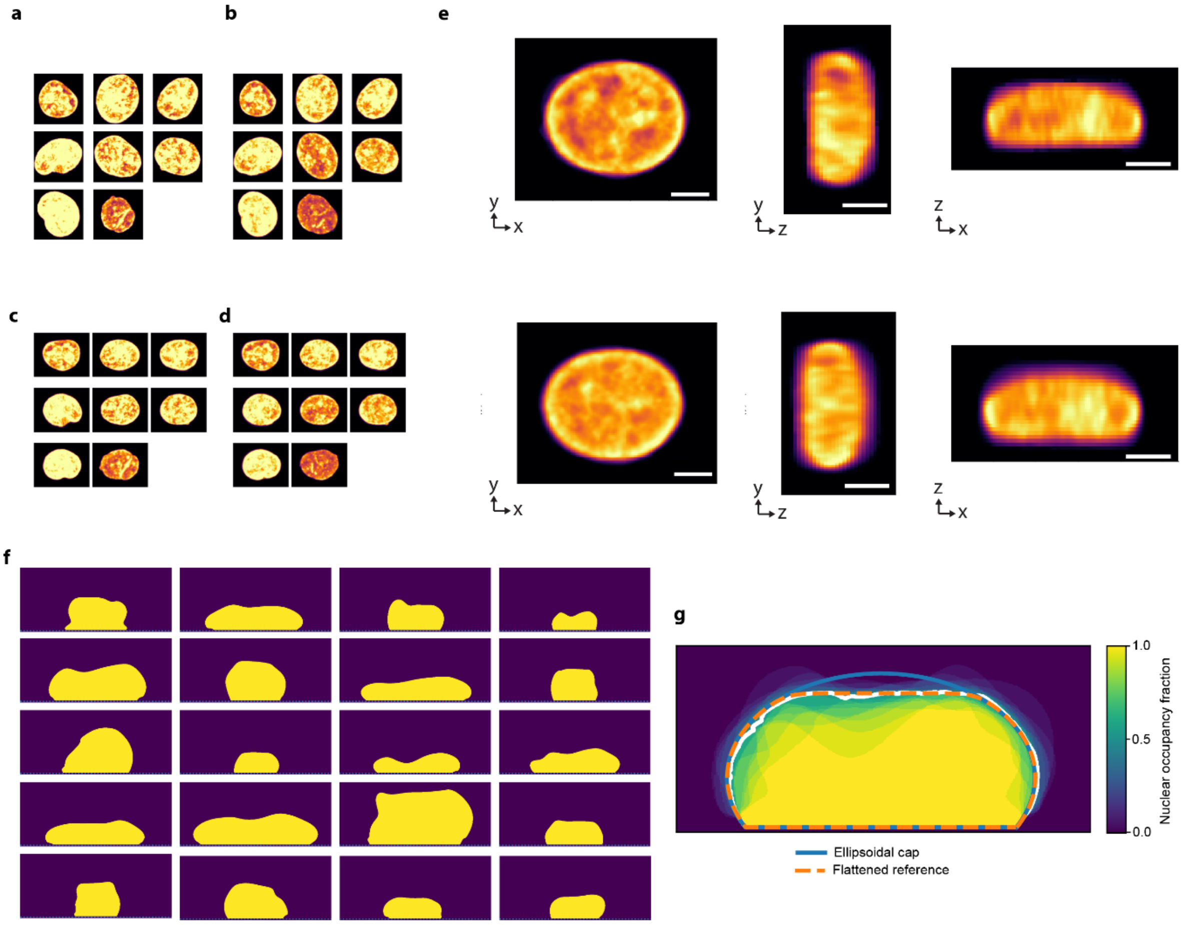



**Supplementary Fig. 1 | Nuclear-shape alignment and synthetic validation.** **a,b**, XY maximum-intensity projections of eight individual nuclei stained with Hoechst before (a) and after (b) hypoosmotic shock. **c,d**, The same nuclei after alignment to their principal axes and scaling to the mean principal-axis lengths of the corresponding before-shock (c) and after-shock (d) conditions (see methods). **e**, Orthogonal central sections (XY, YZ and XZ) through the averaged three-dimensional nuclear intensity distributions before (top) and after (bottom) hypoosmotic shock. Nuclear intensity was normalized before averaging, random 180 degree in-plane rotations were applied to suppress directional bias. Scale bar is 5 μm. **f**, Twenty synthetic (simulated) nuclear cross-sections generated from truncated ellipsoidal caps with variable semi-axis lengths, where a defined apical flattening and local contour perturbations have been applied. These sections are then subjected to the same alignment and scaling procedure applied to experimentally measured contours. **g**, Mean intensity of the processed synthetic nuclei, overlaid with the undeformed ellipsoidal-cap reference (solid line) and the flattened ground-truth contour (dashed line), demonstrating recovery of the average deformation and the averaging out of random deformations.

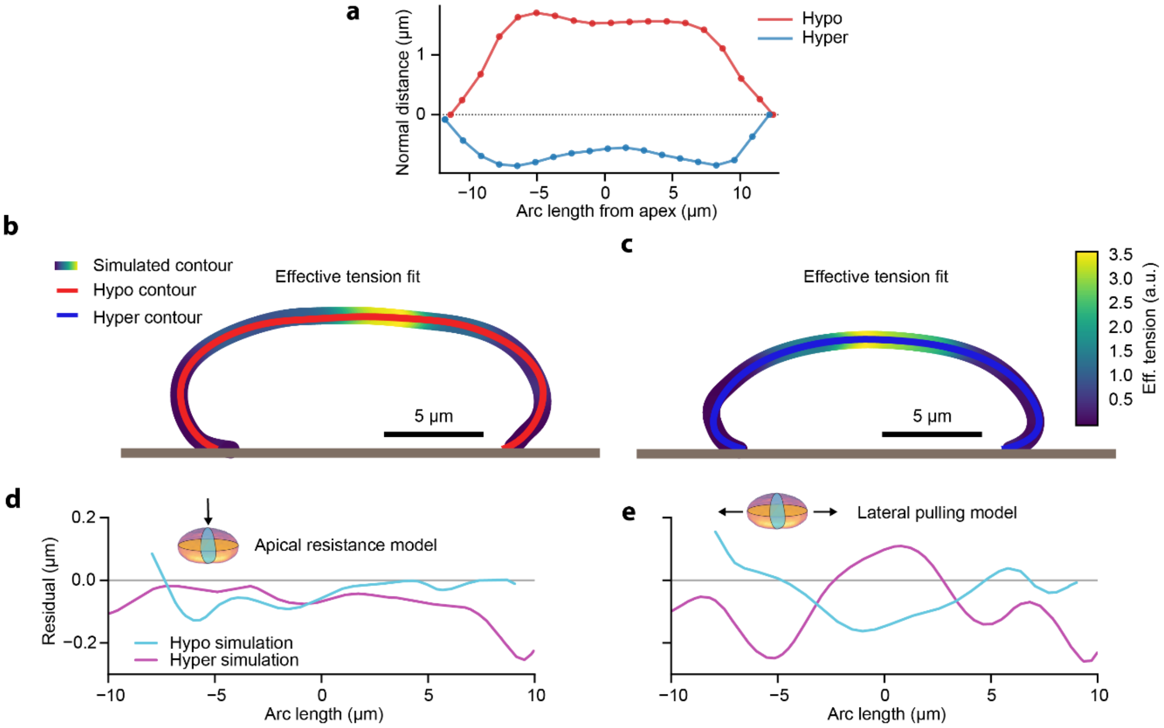


**Supplementary Fig. 2 | Normal displacement and effective-tension model controls.** **a**, Signed normal distance from the isoosmotic pre-shock contour to the matched hypoosmotic (red) and hyperosmotic (blue) contours, plotted against normalized contour position from the nuclear apex. Positive values denote outward displacement and negative values inward displacement. **b,c**, Experimental target contours and contours predicted by effective-tension fitting for hypoosmotic expansion (b) and hyperosmotic compression (c). Predicted contours are colored by the locally inferred effective tension; the reference contours in red and blue correspond to the measured contours. **d**, Signed normal residuals for the hypoosmotic and hyperosmotic contours obtained with the apical-compression model, plotted along apical arc length. An arclength of 0 is at the apex of the nuclear shape. **e**, Corresponding residuals for the lateral-pulling model.

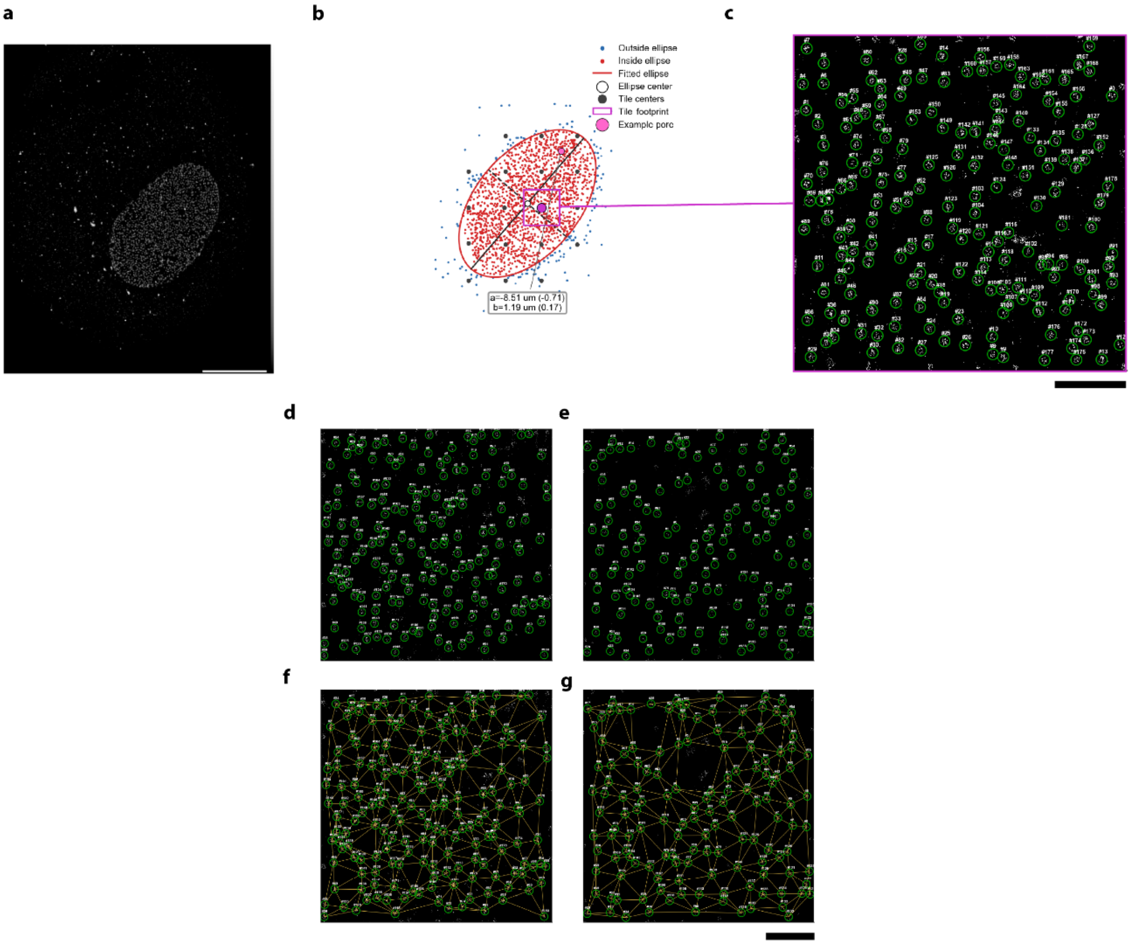


**Supplementary Fig. 3 | Mapping NPC positions onto nuclear geometry and analysis of local spacing. a,** Low-resolution overview of a STORM acquisition of a NUP62-labelled nuclear envelope. Scale bar, 10 µm. **b,** Detected NPC positions were reconstructed in the nuclear coordinate system and registered relative to an ellipse fitted to the nucleus. The ellipse centre and long and short semi-axes provide a common geometric reference for locating each NPC on the nucleus. The 5 × 5 µm footprint of an example tile is indicated. An independently selected example NPC illustrates how its position is resolved along the long and short axes of the fitted ellipse. **c,** Re-rendered localization tile showing the underlying NUP62 signal and the corresponding NPC detections. **d,e,** Representative 5 × 5 µm tiles illustrating higher NPC density in an isoosmotic control nucleus (d) and lower density following hypoosmotic shock (e). Green circles identify detected NPCs. **f,g,** The same fields after Delaunay triangulation of the NPC centres. The triangulation connects neighbouring NPCs and provides the local pore-to-pore distances used to quantify changes in NPC spacing.

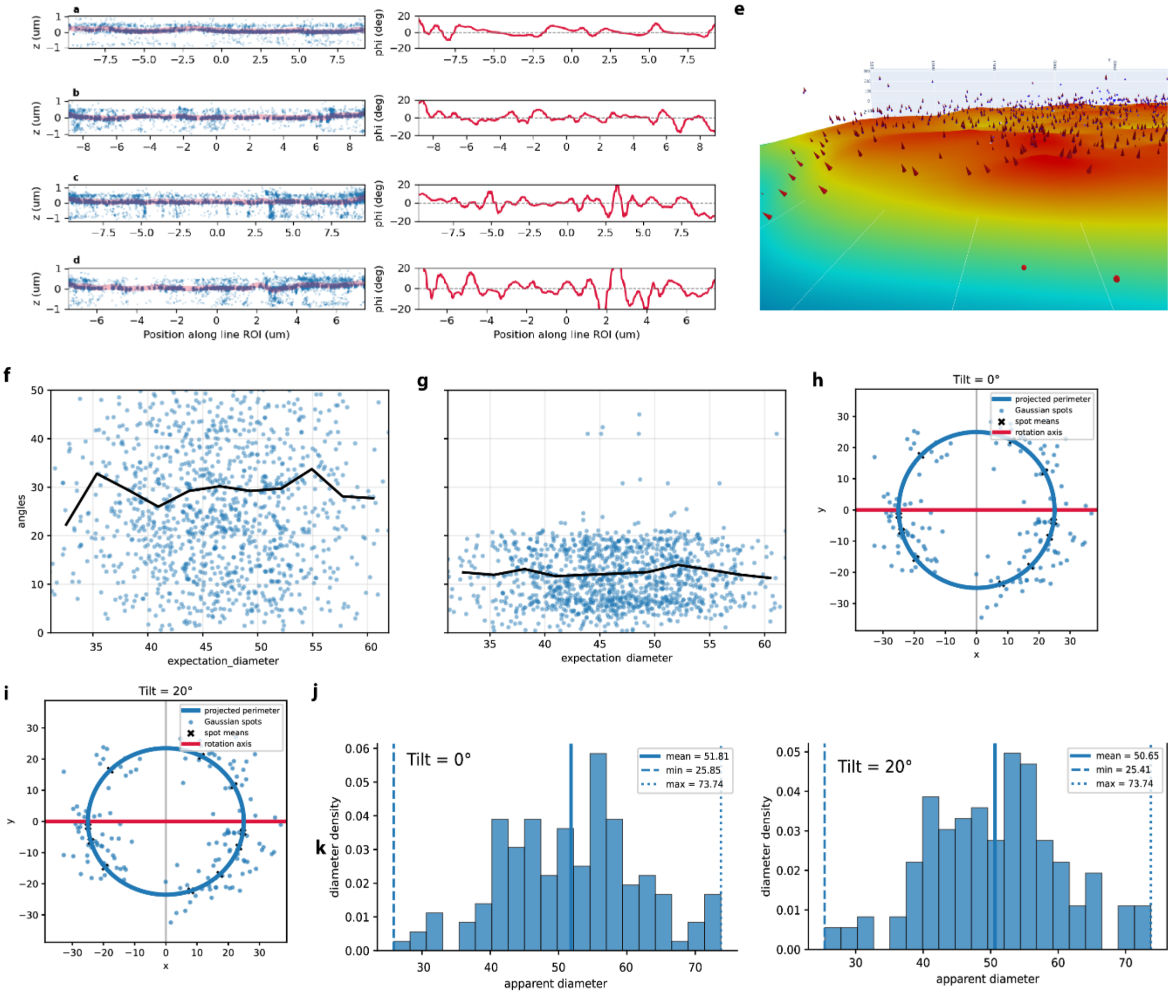


**Supplementary Fig. 4 | NPC inclination does not bias overall radius quantification. a-d,** Representative cross-sections through NPC-labelled nuclear envelopes (left) and the corresponding local pore-normal angles derived from the surface profiles (right), shown for two hypoosmotic (a,b) and two hyperosmotic nuclei (c,d). Local inclinations fluctuate along the nuclear surface rather than forming a sustained tilt across the nucleus. **e**, Three-dimensional reconstruction of an NPC-labelled nuclear surface showing the locally determined surface-normal vectors. **f,g**, NPC surface angle plotted against expectation diameter using the unsmoothed (f) or smoothed (g) surface estimate; black lines show binned means. Smoothing reduces noise-driven angular fluctuations, while neither estimate reveals a systematic relationship between NPC inclination and measured diameter. **h,i,** Projection of the same simulated 50-nm pore at 0° and at a deliberately high inclination of 20°, at the edge of our observed distribution. The pore was represented by ten Gaussian-labelled ring positions with 15 localizations per position and a localization precision of 5 nm. **j,** Apparent diameters from the simulated localizations at 0° and 20° inclination, for the single pores in h and i. Even under the assumption that all NPCs in one condition were untilted while all NPCs in another were consistently inclined by 20°, the mean apparent diameter would change by only 1.2 nm. Experimentally, NPC inclination varies locally across the nuclear surface and shows no systematic relationship with pore diameter (f,g), making a condition- and position dependent bias of this magnitude unlikely.

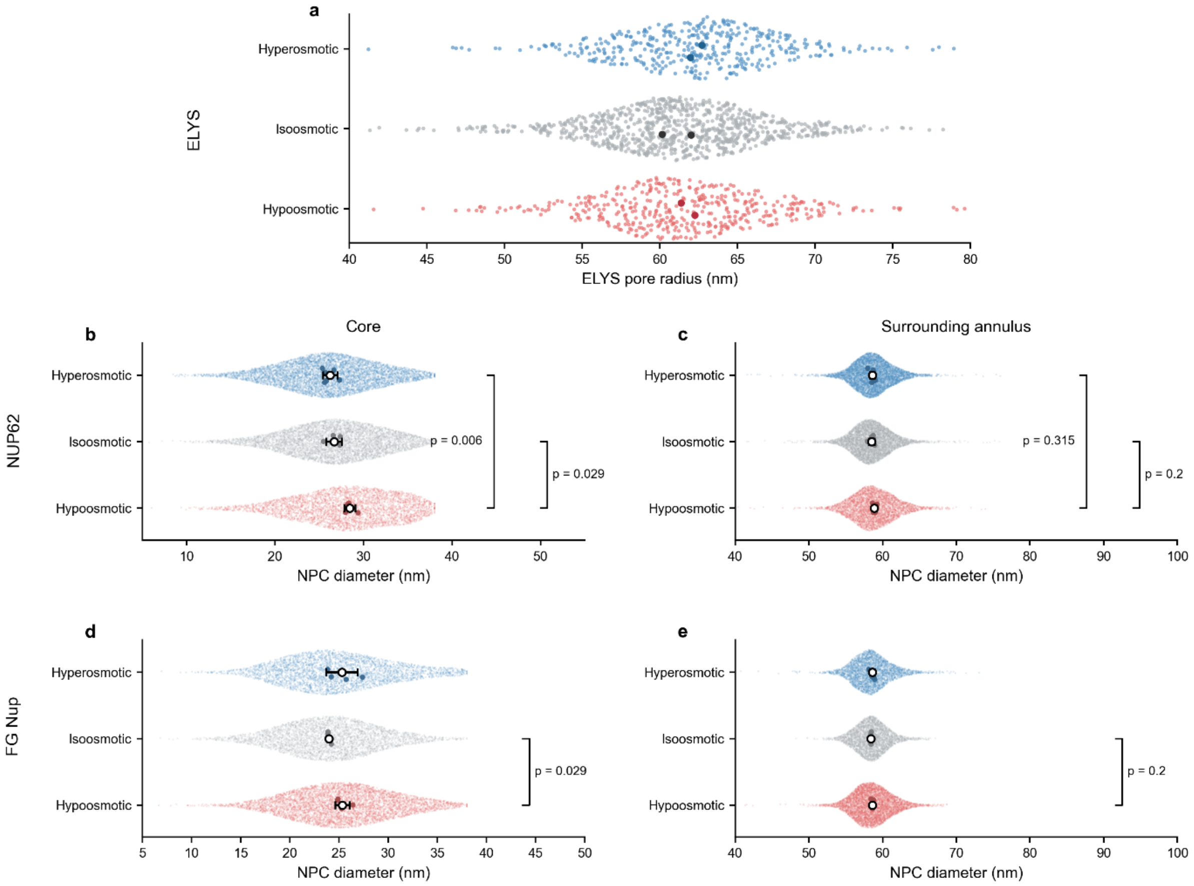


**Supplementary Fig. 5 | Radially resolved NPC dimensions under osmotic shock. a,** Expectation-radius distributions of ELYS-labelled NPCs under isoosmotic, hypoosmotic and hyperosmotic conditions. Pale points represent individual pores and dark points the mean of each nucleus, n=2/2/2. No significant differences were detected between acquisition means using one-sided Mann–Whitney U tests. **b,c,** NUP62 NPC diameters estimated separately from fluorescence within radial intervals of 0–20 nm (**a**) and 20–40 nm (**b**) from the fitted pore center. **d,e,** Corresponding analysis of FG Nup-labelled NPCs. Pale points represent individual pores, dark points the mean of each nucleus and open circles the mean ± SD across nuclei (n=7/4/4 NUP62-labelled nuclei and n=4/3/4 FG Nup-labelled nuclei under hyperosmotic, isoosmotic and hypoosmotic conditions, respectively). Differences between osmotic conditions are confined to the inner radial interval, whereas the outer interval remains unchanged. Together with the more peripheral position of ELYS relative to NUP62 shown in Fig. 2h, this indicates that the observed changes do not reflect a uniform radial displacement of all NPC-associated labels, but a spatially selective change within the central NPC region. Brackets show nucleus-level Mann–Whitney U tests.

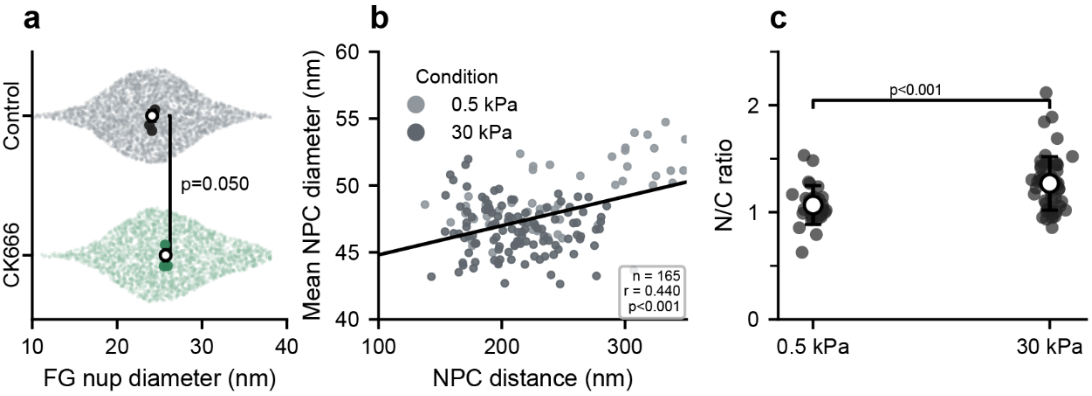


**Supplementary Fig. 6 | FG-Nup diameter, nuclear transport and local NPC spacing under mechanical perturbations.** **a**, Mab414-labelled FG-Nup diameter in control and CK666-treated cells. Pale points represent individual NPCs, dark points nucleus-level means and open circles the mean of the nuclear means. (3,398/2,746 NPCs from $n=3/3$ nuclei for control/CK666, respectively; one-sided Mann-Whitney U test on nucleus-level values, $p=0.050$). **b**, Mean NUP62 diameter plotted against mean local Delaunay neighbor distance for cells on 0.5 kPa and 30 kPa substrates. Each point represents a local group of 30 NPCs ($n=165$ groups in total; 51/114 groups from 4/8 nuclei on 0.5/30 kPa substrates). The line is a linear regression across both conditions (Pearson $r=0.440$, $p<0.001$). **c**, Sencyt nuclear-to-cytoplasmic fluorescence ratio in cells cultured on 0.5 kPa and 30 kPa substrates ($n=30/53$ nuclei, respectively; one-sided Mann-Whitney U test). Open circles show mean +/- s.d.

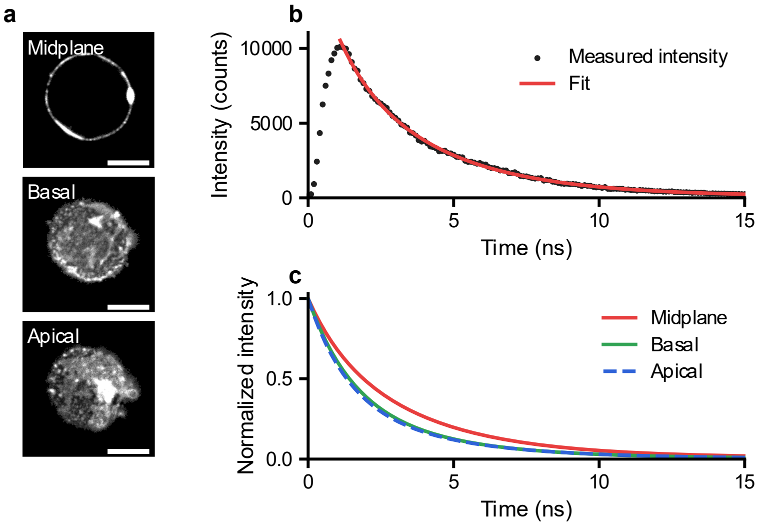


**Supplementary Fig. 7 | | Fluorescence lifetime imaging of NE membranes, stained with FLipper-TR, under mechanical perturbations. a**, Representative intensity images of a compressed, isolated nucleus labelled with Flipper-TR at the planes imaged for lifetime quantification: mid plane, basal plane and apical plane. Scale bar, 5µm **b**, Example of a fluorescence intensity decay profile integrated over the entire image stack (after background removal) across a 25 ns time window. Dots represent the experimental data, showing the characteristic rapid intensity rise followed by a multi-exponential decay. The red line indicates a two-tail exponential fit from which the intensity weighted lifetime is calculated, to obtain the plot in Fig 4k. **c**, Representative comparison of the fits of Flipper-TR decay kinetics for the three planes of a single isolated compressed nuclei: midplane (red curves) exhibits a slower decay time compared with apical and basal.
